# Genetic Ancestry Annotation of Single Cell Atlases Identifies Underrepresented Populations

**DOI:** 10.64898/2026.12.08.772156

**Authors:** Drew R Neavin, Ellaine Chou, Hao Lawrence Huang, Gabe O’Reilly, Blake Bowen, Victor Borda, Kian Hong Kock, Kavitha Sudhakar, Scarlett Marx, Sara E. Simmonds, Satupa‘itea Viali, Yii-Der Ida Chen, Wayne H-H Sheu, Omar Caceres-Rey, Carlos Padilla, Alex P Sanchez-Covarrubias, Sophia HL George, Shyam Prabhakar, Timothy O’Connor, Joseph E Powell

## Abstract

Single-cell atlas initiatives have established reference maps of cellular diversity across the human body, yet the donor diversity underpinning these resources has never been systematically evaluated. Genetic ancestry is a fundamental determinant of variation in gene expression but remains largely uncharacterised in single-cell atlases. To address this, we developed scAncestry, which infers genetic ancestry and admixture directly from single-cell sequencing data, recovers 18-fold more high-confidence variants than existing approaches, and achieves genotype accuracy of 98.7% (*R²*=0.99 concordance with whole-genome sequencing). Applying scAncestry across more than 57 million cells from 15,185 samples spanning the Human Cell Atlas, CZ CELLxGENE, the Human Tissue Atlas Network, and HuBMAP, we find that 77% of donors are of European-like genetic ancestries, a bias that is consistent across all four repositories and that has increased over time despite rapid growth in sample numbers. Ancestral diversity is further unevenly distributed across tissues. While blood supports meaningful cross-population comparisons, organs such as eye, kidney, and pancreas remain nearly exclusively of European-like ancestry. Focusing on peripheral blood mononuclear cells, we demonstrate that genetic ancestry influences the expression of 8,263 genes, more than either age (3,178 genes) or sex (1,864 genes). These effects are highly cell-type-specific, with 77% of ancestry-associated genes detectable in only a single cell type, compared to 52% associated with disease, and 34% with donor identity. This specificity means that ancestry effects are systematically missed when cells are analysed at coarse resolution. Finally, we show that state-of-the-art single-cell foundation models, including scGPT and scVI, fail to recover genetic ancestry from transcriptomic data. All approaches perform no better than chance for admixed individuals with majority ancestry percentages below 65, and systematically misclassify African-like and Indigenous American-like donors as European-like, directly reflecting the ancestral imbalance in their training corpora. Collectively, these findings establish the first atlas-scale map of genetic ancestral diversity in single-cell resources, quantify the biological consequences of underrepresentation, and provide both a framework and a baseline for building more equitable human cell atlases.

## Introduction

Human genetic diversity is a fundamental axis of biological variation. Genetic ancestry shapes transcriptional programmes across cell types^1,2^, drives population differences in molecular quantitative trait loci^3–5^, and contributes to variation in disease susceptibility, severity, and therapeutic response^6^. These effects are observed across organs, developmental stages, and environmental contexts, reflecting how evolutionary history intersects with local adaptation to shape the molecular architecture of human biology. Understanding how genetic ancestry interacts with cellular identity to shape physiological and pathological states is therefore essential for building generalisable models of human biology.

Despite this, global genetic diversity remains severely underrepresented in biomedical resources^7,8^. This gap is well documented across genome-wide association studies^9^, stem cell repositories^10^, and large reference cohorts^11^, and its consequences are increasingly recognised: findings extrapolated from non-representative datasets may not translate equitably across populations, potentially compounding health disparities^11^. These representational gaps rarely arise from exclusion. Rather, they reflect structural factors including: convenience of sampling; the concentration of sequencing infrastructure and clinical biobanking networks in high-income countries; and funding mechanisms that continue to favour accessible, well-characterised biospecimens^12^. Nonetheless, the downstream consequences for biological inference and translational applicability are real and largely unquantified.

Single-cell atlases have transformed our ability to map the cellular composition of tissues across the human body. Landmark initiatives, including the Human Cell Atlas^13^ and subsequent organ-focused consortia, CZ CELLxGENE^14^, the Human Tumour Atlas Network^15,16^, and HuBMAP^17^, have cumulated datasets with unprecedented cellular resolution, revealing developmental hierarchies, regulatory circuits, and disease-associated cellular states that were previously inaccessible. These resources are increasingly used as reference frameworks for interpreting cellular heterogeneity across biological contexts, making the assumptions embedded in their construction consequential for the field as a whole. While these atlases catalogue cellular diversity in extraordinary detail, the genetic diversity of the donors who contributed to them has never been systematically characterised. It is not known which ancestral populations are represented, to what extent, in which tissues, or how representation has changed as these resources have grown. This blind spot has profound implications: if the reference cellular landscapes encoded in these atlases disproportionately reflect a narrow slice of human genetic diversity, their utility as universal references is fundamentally limited.

Inferring genetic ancestry from single-cell sequencing data poses considerable technical challenges. Unlike whole-genome sequencing or genotype array data, which provide dense and relatively unbiased genome-wide variant coverage, single-cell sequencing captures only a sparse, assay-dependent subset of loci. Substantial allelic dropout, reference-mapping biases, and technology-dependent coverage patterns further compound this sparse coverage. Multiomic assays introduce further complexity through differing error profiles and modality-specific depth variation^18^. These constraints have limited the routine integration of ancestry annotation into single-cell pipelines and prevented atlas-level benchmarking of population representation^19,20^. Existing variant-calling approaches designed for single-cell data recover too few ancestry-informative variants with sufficient accuracy to support robust population inference at scale, particularly in low-coverage samples and for admixed individuals. As a result, the field has lacked both the tools and the systematic data needed to characterise ancestry representation across single-cell resources.

Here, we address this representational gap comprehensively. We first developed scAncestry, a method that accurately infers genetic ancestry and admixture directly from single-cell sequencing data by calling genotype likelihoods from aligned reads, imputing low-coverage variants, and projecting samples into a globally diverse reference principal component space. Benchmarking against existing approaches, scAncestry recovers 18-fold more high-confidence variants while improving genotype accuracy from 89.9% to 98.7%, with admixture estimates concordant with whole-genome sequencing at *R²* = 0.99. Applying scAncestry at scale across more than 57 million cells from 15,185 samples spanning the Human Cell Atlas (HCA)^13^, CZ CELLxGENE^21^, HTAN^15,16^, and HuBMAP^17^, we provide the first systematic, cross-atlas map of genetic ancestral diversity in single-cell resources. We find that 76.6% of donors are of European ancestry, a bias that is pervasive across consortia and that has increased over time despite rapid growth in sample numbers. Ancestral representation is unevenly distributed across tissues, with implications for which organ systems can currently support ancestry-aware analyses. Focusing on peripheral blood mononuclear cells (PBMCs), the tissue with the broadest ancestral coverage, we demonstrate that: genetic ancestry influences the expression of more genes than either age or sex; that these effects are highly cell-type-specific and are systematically overlooked at coarse cellular resolution; and that state-of-the-art single-cell foundation models fail to recover ancestry from transcriptomic data, with systematic misclassification patterns that mirror the representational biases in their training corpora. Together, these findings establish a field-level baseline for ancestral diversity in single-cell resources, quantify the biological consequences of underrepresentation, and provide a framework for building more equitable human cell atlases.

## Results

### Accurate annotation of genetic ancestry and admixture from single-cell RNA-seq data

Unlike whole-genome sequencing (WGS) or genotype array data, which provide dense, relatively unbiased genome-wide coverage of variants, single-cell methods capture sparse, technology-dependent subset of loci, with substantial allelic dropout and uneven coverage across cells. This results in an incomplete and biased representation of ancestry-informative variants, which are transcribed at varying levels. Collectively, this limits both the resolution and robustness of ancestry inference compared to standard genotype-based approaches. To overcome these challenges, we developed scAncestry, a method that accurately annotates genetic ancestry and admixture from single-cell data (**Figure 1A**). scAncestry infers genotype likelihoods directly from aligned reads, starting with BAM/CRAM files, and filters them to retain high-confidence alignments (**Methods**). Variant-level information is subsequently extracted from expressed loci^22^ (UMI ≥ 1). Given the sparse and uneven coverage inherent to single-cell technologies, genotype likelihoods are leveraged rather than hard genotype calls to maximise information retention. Variants with low coverage are imputed^23^, and unlinked variants are removed^24^.

**Figure 1.**
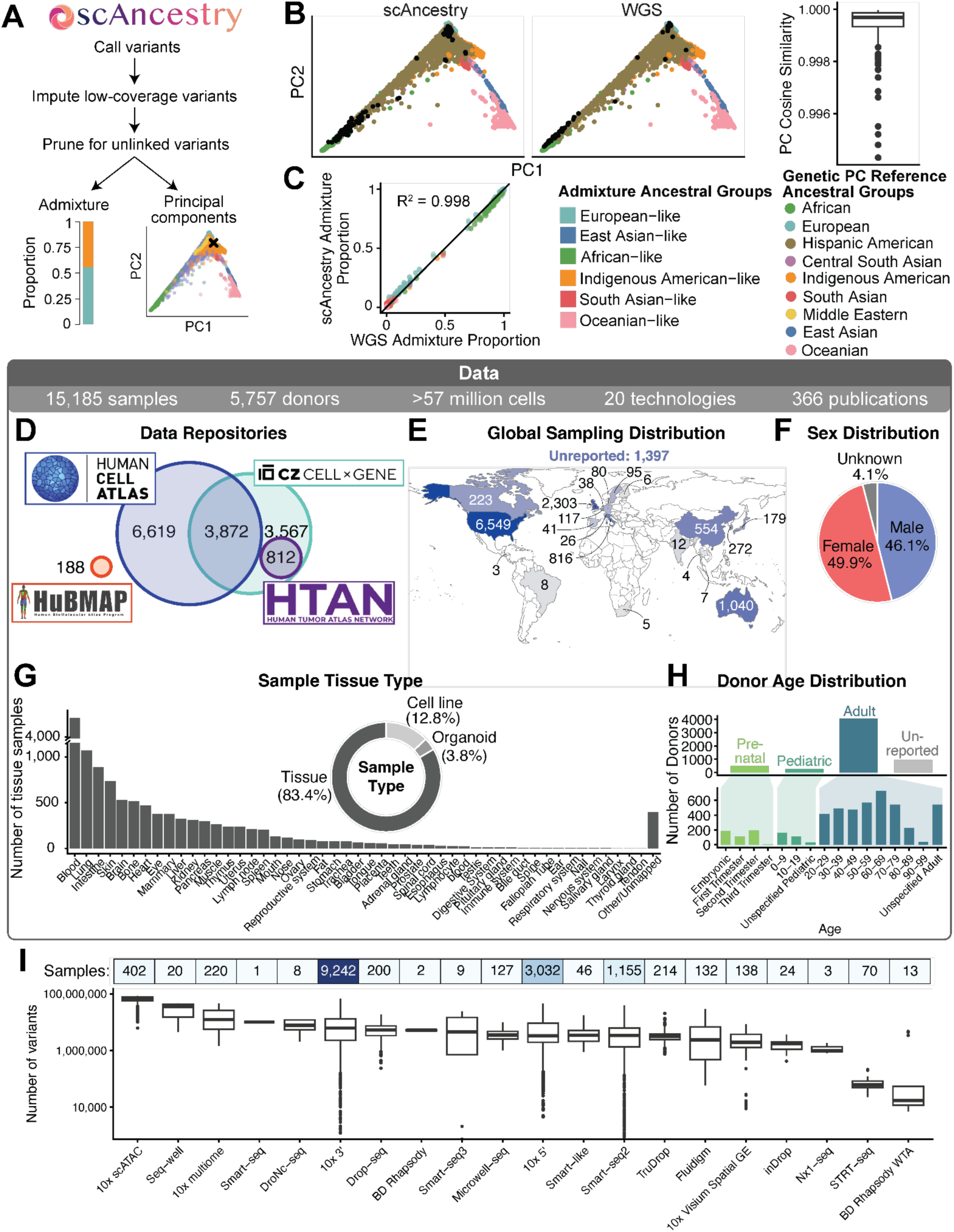
| Global Landscape of Demographic and Genetic Ancestral Diversity in Cell Atlases. **(A**) scAncestry workflow, consisting of sample curation, variant calling, low-coverage variant imputation, and pruning for unlinked variants. (**B**) scAncestry provides genetic ancestry PCs with high accuracy compared to WGS estimates. Colored points are the reference populations and the black points are the samples. (**C**) Admixture estimates between WGS and scAncestry estimates are highly accurate (**D**) Integrated Data Resource, illustrating the integration of major consortia including the HTAN, HCA, HuBMAP, and others. The current dataset comprises 15,185 samples from 5,798 donors, representing over 57 million cells derived from 366 publications. (**E**) Global Sampling Distribution: Map illustrating the worldwide distribution of sample collection sites, with corresponding sample counts for each geographical region. (**F**) Sex distribution among donors is nearly balanced, with 46.1% male and 49.9% female. (**G**) Distribution of sample types across the atlas, categorised into Tissue (83.4%), Cell line (12.8%), and Organoid (3.8%). (**H**) Age distribution shows a predominant representation of adults, alongside prenatal and pediatric cohorts. Detailed breakdown of the number of donors across different age brackets, ranging from prenatal to 90-99 years. (**I**) Sequencing Technologies: Comparison of the number of variants identified across different single-cell and spatial technologies. HCA: Human Cell Atlas; HTAN: Human Tumor Atlas Network; HuBMAP: Human BioMolecular Atlas Program.

Variants were called per donor, and samples were projected onto a combined genotype reference panel (**Methods**) using a Procrustes-aligned principal component framework^25^, enabling placement within global population structure despite incomplete variant overlap across samples. Admixture proportions were estimated by modelling ancestry components from genotype likelihoods under a maximum-likelihood framework^26^. Accurate genetic ancestral inference requires sufficient overlap between query and reference variants (>20,000 loci) and high concordance with the reference principal component (PC) space (**Figure 1B**) (Procrustes similarity >0.991). This integrated approach enables accurate reconstruction of genetic ancestry and admixture from sparse genetic variation and comparison across single-cell technologies and datasets. Estimation of admixture from scAncestry was highly concordant with estimates made directly from WGS data (**Figure 1C**; *R*^2^ = 0.99).

Benchmarking against Monopogen^27^, a single-nucleotide variant-calling method for single-cell sequencing data, we demonstrated that scAncestry recovers 18-fold more high-confidence variants while simultaneously improving genotype accuracy from 89.9% for Monopogen to 98.7% for scAncestry (**Supplementary Figure 1A**). This improvement arises from calling homozygous reference variants, which Monopogen does not do, and more effective modelling of sparse, expression-derived genetic signals, allowing scAncestry to leverage a broader set of informative loci despite uneven transcript coverage and allelic dropout while keeping compute time low (**Supplementary Figure 1B**). As a result, scAncestry increases the number of variants overlapping with reference panels, thereby improving genetic ancestry estimates (**Supplementary Figure 1C)**. These gains were most pronounced in admixed and low-coverage samples, where traditional approaches are particularly susceptible to information loss.

### An integrated cross-atlas corpus of more than 57 million cells reveals pervasive geographic, tissue-specific, and technical sampling biases

To construct a high-resolution map of human cellular architecture, we have curated an extensive single-cell atlas assembled from four major atlas initiatives (HCA^13^, CZ CELLxGENE^21^, HTAN^15,16^, and HuBMAP^17^), comprising of >57 million cells spanning 15,185 biological samples from 5,757 donors (**Figure 1D**). These samples are curated from 366 studies (**Supplementary Table 1**) and profiled across 20 single-cell and spatial technologies (**Supplementary Table 2**). All data were aligned to the same reference genome (GRCh38), ensuring consistent variant annotation between samples. In addition to genetic ancestry and admixture, annotations such as sex, genetic relatedness, geographic collection site, disease state, and tissue type were curated and harmonized across the entire data corpus (see data availability statement).

Geographic representation of sample collection was globally distributed but markedly uneven, with substantial concentration in North America (55%), Europe (28%), and parts of East Asia (8%) and Oceania (8%), and comparatively limited coverage across Africa (0.04%), South America (0.06%), the Middle East (0%), and many low- and middle-income regions (**Figure 1E**). This imbalance is broadly consistent with known disparities in biomedical research infrastructure, sequencing capacity, biobanking networks, and funding investment. An immediate consequence is that a large fraction of global human genetic diversity is likely to be underrepresented in current single-cell resources, particularly for populations with historically limited participation in genomic studies. A further downstream implication is that evaluating how genetic background interacts with environmental exposures, lifestyle, geography, or local disease burden to shape cellular phenotypes will remain challenging until broader and more equitable sampling is achieved.

Sex metadata were available for the majority of donors, revealing an overall balanced representation of biological sex across the integrated resource (**Figure 1F**). A total of 49.9% of samples were annotated as female and 46.1% as male, while 4.1% were classified as unknown or unreported. Where possible, a LASSO logistic regression model was used to predict sex based on gene expression (**Supplementary Figure 2A**). Predicted sex was consistent with reported sex for 97% of samples (**Supplementary Figure 2B**). Sex prediction was unreliable when samples had too few cells or were of poor quality (**Supplementary Figure 2C**). In those cases, reported sex was used (8.8% of samples) for a total of 95.9% of donors with sex curated.

Primary tissues comprised the majority of samples (83.4%), with additional representation from cell lines (12.8%) and organoids (3.8%), enabling integrated analysis of both *in vivo* and model systems. Samples mapped to 341 tissue or model systems across 50 organ systems (**Supplementary Table 3)**, and were highly skewed toward a limited subset of tissues (**Figure 1G**), with 27.8% of samples from circulating immune cells (91.0% of which are from peripheral blood mononuclear cells), 7.0% and 5.7% from lung and gastrointestinal tissues, respectively, and 28 tissues with data collected from fewer than 100 samples. The correlation between the number of cells and donors across tissues was high (*r=0.85;* **Supplementary Figure 3A**), indicating that the representation of demographic and genetic ancestral diversity in cell atlases for lowly assayed tissues will be drawn from a limited sample of the population. Thirty-three percent of donors had more than one sample in this data corpus, with one donor from *Tabula Sapiens*^28^ having 390 samples (**Supplementary Figure 3B**).

Age annotations further demonstrated a broad but uneven life-course representation (**Figure 1H**). Prenatal (8.6%) and pediatric (4.8%) samples were well represented in selected organ systems, such as blood (20% of pediatric samples) and lung (8% of all prenatal samples), reflecting focused efforts to map developmental trajectories. The majority (70.1%) of annotated donors were adults (18-99), consistent with the predominance of adult clinical and tissue-biobanking studies in current atlas resources. Samples spanned prenatal development through to older adulthood, enabling interrogation of the impact of genetic ancestral diversity across multiple stages of human biology; however, existing single-cell datasets remain biased toward adult donors, with comparatively limited representation of the pediatric and ageing populations.

Data were generated across a diverse set of single-cell capture platforms, revealing substantial technology-dependent differences in the amount of genetic information recoverable per sample (**Figure 1I**). The mean number of detectable variants ranged from 68,514 (STRT-seq) to 62.6 million (10x scATAC-seq) across modalities, underscoring the profound influence of assay type on the detection of ancestry-informative signals. The dominant factor explaining this variation is the underlying genomic substrate being interrogated. Chromatin accessibility-based methods, which sample a broad landscape of open regulatory DNA across the genome, yield substantially more detectable variants than transcriptome-based approaches, which detect signal only from expressed loci. RNA-based platforms, therefore, recover a smaller, expression-dependent subset of variants that is further shaped by cell type and transcriptional state. Technical parameters, including capture efficiency, sequencing depth, library complexity, read length, and alignment performance, likely accounted for residual variation across modalities. Despite this technological heterogeneity, scAncestry produces consistent ancestry estimates across platforms, and because inference is performed per sample, these estimates can be shared and compared across labs and consortia without the need to share raw sequencing data.

### Cell atlases are biased toward individuals of European genetic ancestry

We next quantified the distribution of genetic ancestry and admixture across the integrated atlas to establish a baseline view of population representation at single-cell resolution. Systematic characterisation of ancestry composition across all samples provides a data-driven assessment of which populations are represented, to what extent, and at what resolution. To this end, we inferred global ancestry and admixture proportions for each donor using scAncestry. We aggregated these across studies, tissues, and platforms, enabling direct quantification of population-level representation and identification of over- and under-represented ancestral groups. This framework provides a foundation for assessing how genetic background contributes to cellular heterogeneity and for interpreting downstream analyses in the context of sampling bias.

To visualise population structure across the atlas, we projected each donor into a reference PC space derived from whole-genome sequencing data of globally diverse populations, including African, Hispanic/Latino, Indigenous American, Middle Eastern, European, Central/South Asian, South Asian, East Asian, and Oceanian cohorts (**Figure 2A**). Global genetic diversity was captured across 10 principal components (**Supplementary Figure 4A**) onto which single-cell–derived samples were mapped using a projection framework (**Supplementary Figure 4B**). PCs 1 and 2 from the reference defined the major axes of global genetic variation (**Figure 2A**).

**Figure 2.**
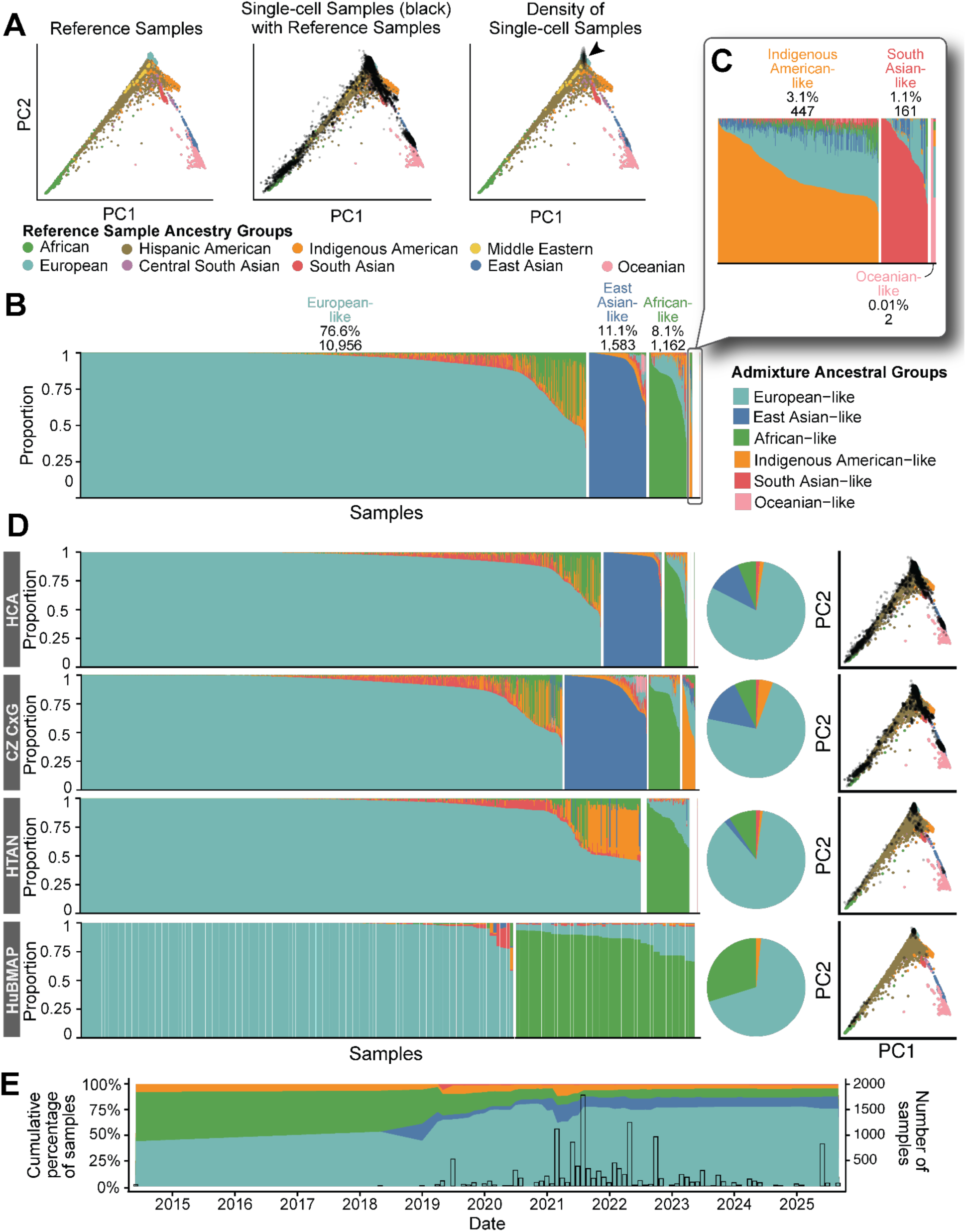
Global distribution of genetic ancestry and admixture across the integrated single-cell atlas. (**A**) Projection of single-cell samples into a reference principal component (PC) space constructed from whole-genome sequencing data of globally diverse populations. Reference samples define major continental ancestry clusters, and projected single-cell samples recapitulate this structure. Arrow points to the region of high density in the right panel (**B**) Admixture profiles for all samples (*n* = 15,185), showing the proportions of genetic ancestry components inferred for each individual across reference populations. (**C**) Zoomed in visualisation of the admixture profiles of samples with the largest proportion of their genome attributed to Indigenous American-like, South Asian-like and Oceanian-like ancestries. (**D**) Ancestry composition stratified by source consortium (HCA, CZ CxG, HTAN, and HuBMAP), demonstrating broadly consistent patterns across datasets with dataset-specific variation in representation. (**E**) Temporal trends in ancestry representation from 2015 to 2025, showing changes in sample number and proportional ancestry composition over time. Together, these analyses reveal that, despite the scale of current single-cell resources, genetic ancestry representation remains uneven, with a strong predominance of European-like ancestry and limited representation of several global populations. HCA: Human Cell Atlas; CZ CxG: Chan Zuckerberg CELLxGENE; HTAN: Human Tumor Atlas Network; HuBMAP: Human BioMolecular Atlas Program.

We present three complementary views of this PC space. First, the reference panel defines well-resolved population clusters corresponding to major continental ancestry groups. Second, single-cell samples projected into this space recapitulate the overall structure of global genetic diversity, demonstrating concordance between sparse transcriptome-derived genotypes and genome-wide reference variation. Third, density-based visualisation of the projected single-cell samples highlights the relative representation of different ancestral groups within the atlas (**Figure 2A**). Collectively, these results confirm that ancestry inference from single-cell data is sufficiently robust to recover major population structure, while also revealing pronounced differences in sampling density across ancestry groups, consistent with the uneven geographic and demographic representation observed across the underlying datasets.

We next examined admixture profiles to characterise the contribution of multiple ancestral lineages within individuals (**Figure 2B**). Genetic admixture reflects the proportion of an individual’s genome derived from different ancestral populations and provides a more nuanced representation of genetic background than discrete population labels. Admixture estimation is particularly important in large-scale human datasets, where historical population mixing is common and can influence both genetic architecture and downstream cellular phenotypes. To enable population-level comparisons, we classified each donor by the majority component of their inferred ancestry, defined as the largest proportion of genetic contribution from the reference populations. While this approach simplifies continuous admixture into a single primary ancestry label, it provides a practical framework for evaluating representation and comparing diversity across major population groups at scale.

Across the atlases, most samples demonstrated genetic ancestries most similar to European-like ancestral backgrounds (76.6%), while other groups remained substantially underrepresented. Samples with ancestral backgrounds most similar to South Asian and Oceanian ancestries, in particular, accounted for only a small fraction of the dataset (1.1% and 0.01%, respectively) (**Figure 2C**). This imbalance mirrors the geographic and funding disparities and indicates that large segments of global genetic diversity remain undersampled in current single-cell resources. These findings highlight a clear opportunity to broaden the ancestral diversity captured in single-cell atlases. Increasing representation from under-sampled populations will not only improve the generalisability of findings but also enhance the ability to detect ancestry-specific regulatory variation and interrogate gene-environment interactions shaped by both genetic background and local context.

Genetic ancestry estimates were consistent when derived from paired samples or data types from the same donor including between RNA and ATAC profiles from 10x multiomics samples (**Supplementary Figure 5A-B**; *R*^2^ = 0.99 for admixture proportions and 0.99 for PCs), between different samples from the same donor including across different technologies and tissues (**Supplementary Figure 5C-D**; *R*^2^ range: 0.99-1), and between tumour and non-tumour samples from the same donor (**Supplementary Figure 5E-F**; *R*^2^ range: 0.99-1). These results demonstrate the robustness of scAncestry across single-cell capture technologies, genome coverage and tissues, including high accuracy in tumour samples.

We next stratified ancestry composition by source consortium (HCA^13^, CZ CELLxGENE^21^, HTAN^15,16^, and HuBMAP^17^) to assess whether population representation patterns were consistent across contributing datasets (**Figure 2D**). Across all four resources, broadly similar patterns were observed, with a predominant contribution from donors with genetic ancestries most similar to European ancestral background and comparatively limited representation from other populations. This consistency indicates that a single consortium does not drive the overall imbalance in ancestry representation; rather, it reflects a pervasive feature of current single-cell resources.

Despite this general concordance of population bias, notable differences were evident. HuBMAP^17^ showed a relatively greater proportional representation of donors most similar to African ancestries than other resources, whereas CZ CELLxGENE^21^ showed increased representation of donors most similar to East Asian ancestries. These dataset-specific differences likely reflect variation in study focus, geographic recruitment, and contributing cohorts within each consortium. However, they do not substantially offset the overall imbalance in global representation, reinforcing the need for more deliberate inclusion of underrepresented populations in future single-cell initiatives.

We next compared genetic ancestry with self-reported ethnicity. Consistent with previous reports^29^, donors who self-identify as belonging to the same ethnic group exhibit substantial heterogeneity in both genetic principal components and admixture proportions (**Supplementary Figure 6A-B**). Genetic ancestry inferred with scAncestry identifies biological variation that is missed with self-reported ethnicity classifications and is not confounded with non-biological social constructs. This further underscores the importance of estimating genetic ancestry rather than relying on self-reported ethnicity or race labels, which are imperfect proxies for it. Finally, we examined temporal trends in ancestry representation across the atlas based on publication dates from 2015 to 2025 (**Figure 2E**). While overall sample numbers increased from 25 to 15,185 in a decade, genetic ancestral diversity decreased as single-cell datasets expanded rapidly with the proportion of samples that are European-like increasing by 32% since 2015. These findings indicate that, despite substantial growth in dataset size, gains in ancestral diversity have lagged, highlighting an ongoing need for more inclusive sampling strategies in future data-generation efforts.

Collectively, these results demonstrate that current single-cell atlases capture only a limited and uneven subset of global human genetic diversity, despite their increasing scale. Addressing these gaps will be essential to enable equitable and generalisable insights into how genetic variation shapes cellular function across populations.

### Uneven ancestral representation across human tissues constrains ancestry-aware single-cell analyses

We next resolved patterns of ancestral and demographic representation at the tissue level, reasoning that aggregate atlas statistics may obscure tissue-specific imbalances with direct consequences for downstream biological inference (**Figure 3A**). Sample numbers varied by more than an order of magnitude across organs, ranging from 4,173 blood samples to fewer than 200 for ovary, nose, mouth, spleen, and lymph node. Blood, lung, intestine, and brain together accounted for the majority of the resources, reflecting the historical focus of single-cell efforts on accessible material and a small number of high-priority organ systems.

**Figure 3.**
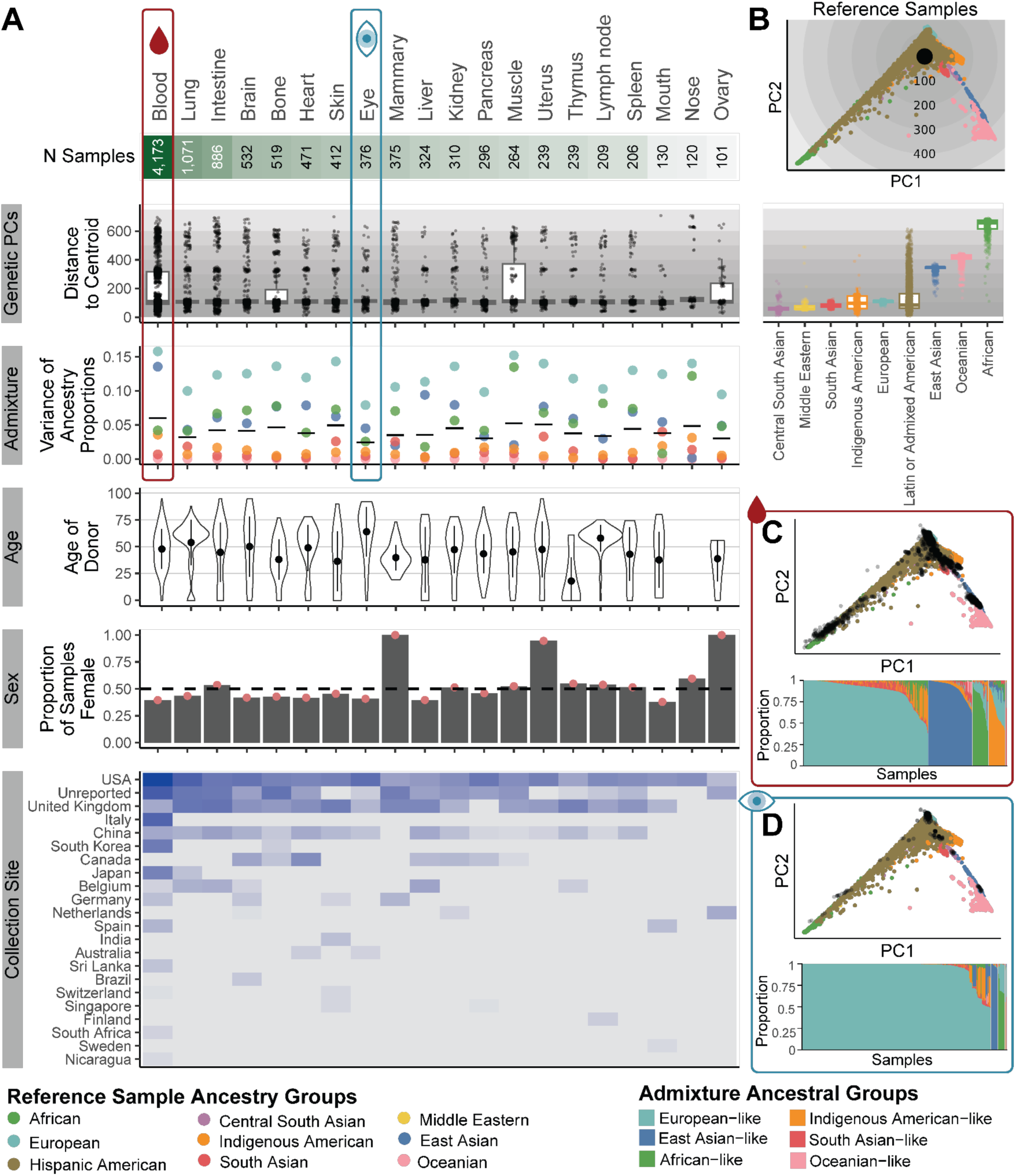
| Tissue-level patterns of ancestral, demographic, and geographic representation. **(A)** Per-tissue summary across the integrated atlas, ordered by sample number. Rows show, from top to bottom: number of samples per tissue; donor distance to centroid in reference PC space (boxplots, black points = individual donors); within-tissue variance in inferred admixture proportions across reference ancestral groups; donor age distribution (violin plots, black points = median); proportion of female donors (bars; dashed line = 0.5; pink points = expected proportion); and collection site (heatmap, shaded by sample count per country). **(B)** Reference PC space constructed from globally diverse whole-genome sequencing data, coloured by reference ancestry group. Top: reference samples shown with concentric distance contours from the global centroid. Bottom: distribution of reference donor distances to centroid, stratified by ancestry group. **(C)** Detailed ancestry profile for blood samples (red box in A). Top: blood donors projected into reference PC space (black points) overlaid on reference samples. Bottom: per-donor admixture proportions across ancestral components. **(D)** As in (C), for eye samples (blue box in A), illustrating the contrasting case of a tissue with narrow ancestral representation.

To enable tissue-level comparison of ancestral spread, we first established a reference framework based on globally diverse whole-genome sequencing data (**Figure 3B**). Reference donors are distributed along the principal axes of global genetic variation, with distance from the global centroid quantifying divergence from the most densely sampled region of PC space. Stratifying reference donors by ancestry group revealed systematic differences in centroid distance: African and Oceanian reference donors occupied the most peripheral positions, East Asian and South Asian reference donors intermediate distances, and European, Latin/Admixed American, and Indigenous American donors clustered closer to the centroid. This structure provides the reference backdrop against which tissue-level ancestral diversity in the atlas can be quantified and interpreted.

Genetic diversity, quantified as donor distance to the centroid in reference PC space, varied substantially across tissues (**Figure 3A**, Genetic PCs). Blood, muscle, and ovary exhibited the broadest spread, indicating wider ancestral coverage. In contrast, tissues such as the lung, eye, kidney, and pancreas were more tightly clustered, consistent with predominantly European-ancestry sampling. Within-tissue variance in admixture proportions mirrored these patterns, with European-, East Asian-, and African-like components contributing most to ancestral heterogeneity. In contrast, South Asian-, Indigenous American-, and Oceanian-like components remained near zero across nearly all tissues (**Figure 3A**, Admixture). This observation indicates that the ancestral diversity in the atlas is unevenly distributed across organ systems and that several tissues provide little representation of multiple major global populations.

To illustrate how these tissue-level disparities manifest in ancestry inference, we examined two contrasting organs in detail (**Figure 3C–D**). Blood, the most heavily sampled tissue, displayed donors distributed broadly across the reference PC space, with admixture profiles spanning European, African, East Asian, and admixed American reference population components (**Figure 3C**). In contrast, eye samples were almost entirely concentrated within the European reference samples, with admixture proportions indicating near-uniform European-like ancestry and minimal contributions from other groups (**Figure 3D**). This juxtaposition demonstrates that, even within a single integrated atlas, the feasibility of conducting ancestry-aware analyses is highly tissue-dependent: well-sampled tissues such as blood support meaningful cross-population comparisons, whereas poorly sampled tissues lack the diversity required to detect ancestry-associated cellular variation.

Demographic metadata displayed both expected biological structure and substantial residual imbalance (**Figure 3A**, Age and Sex). Age distributions were broadly adult-skewed, with notable exceptions including thymus and bone, which captured paediatric and prenatal donors. Sex representation was, as expected, near-complete female for reproductive tissues (mammary, uterus, ovary), but otherwise slightly male-biased across most organ systems, with female donors typically comprising 40–50% of samples. Geographic provenance was dominated by a small number of high-income countries, with the United States contributing the largest share across nearly all tissues, followed by the United Kingdom, Italy, and China; many tissues had no representation from African, South American, or South Asian collection sites (**Figure 3A**, Collection Site). The “Unreported” category was the second-most-frequent collection-site annotation overall, further underscoring metadata inconsistency across contributing studies.

Together, these analyses establish that representation gaps are not uniformly distributed across the atlas but are structured by tissue, with implications for which organ systems can currently support robust investigation of how genetic background shapes cellular phenotypes.

### Genetic ancestry shapes variation in cellular abundance and gene expression across peripheral blood cell types

To characterise the influence of genetic ancestry on cellular abundance and gene expression, we focused on peripheral blood mononuclear cells (PBMCs), the most extensively sampled tissue in the integrated atlas and the tissue with the broadest ancestral representation. Cell types were annotated across four hierarchical levels of resolution, spanning major lineages (lymphoid, myeloid, erythroid, and progenitor compartments) through to fine-grained terminal states including CD4 and CD8 T cell subsets, NK cell populations, B cell maturation stages, dendritic cell subtypes, and monocyte populations (**Figure 4A**). In total, this analysis encompassed 1,626 donors and 2,897 samples, allowing identification of ancestry effects at multiple levels of cellular resolution.

**Figure 4.**
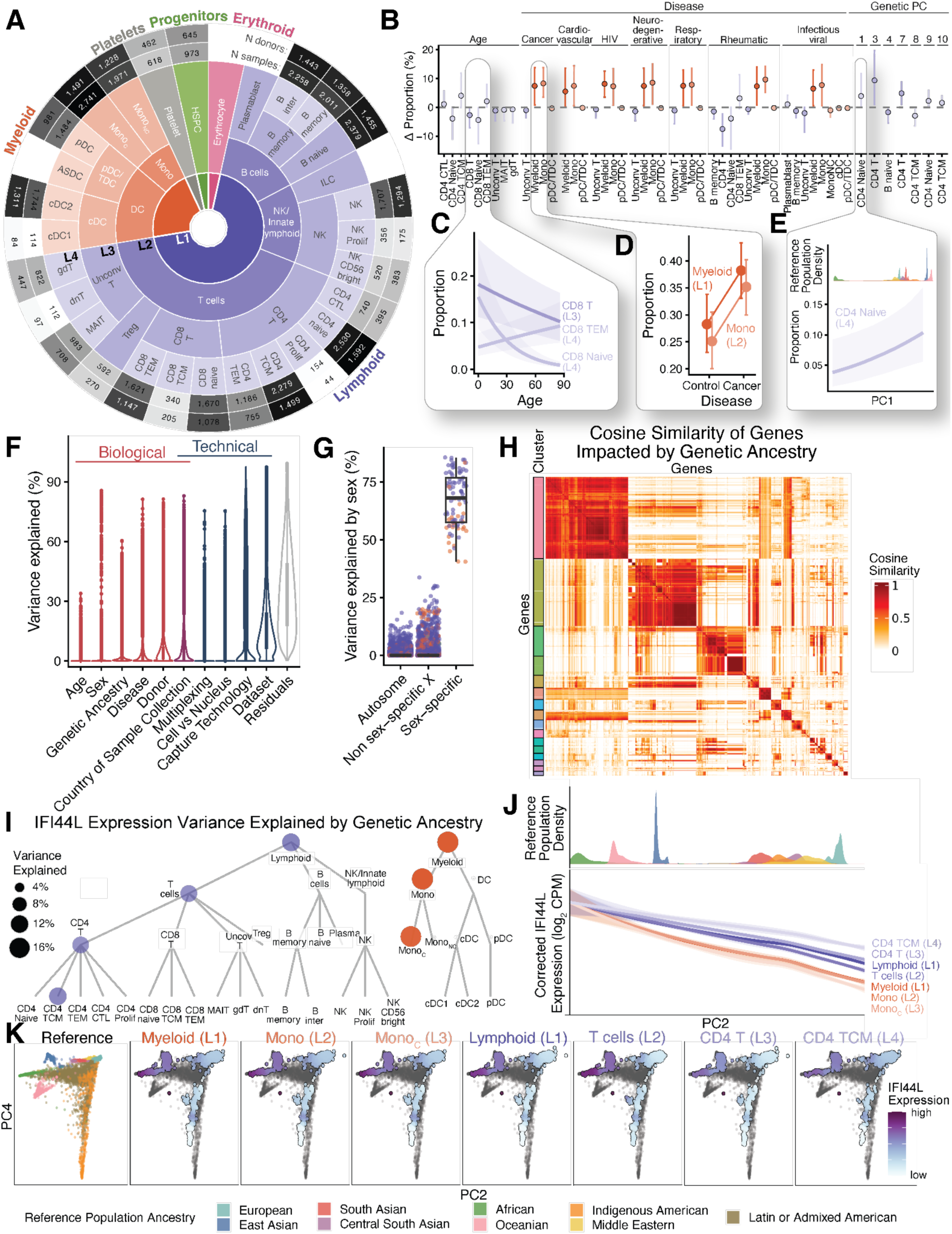
| Genetic ancestry shapes gene expression variation across PBMC cell types. **(A)** Hierarchical annotation of PBMC cell types across four levels of resolution, represented as a sunburst plot. Outer rings indicate the number of donors (second ring from the outer) and samples (outermost ring) contributing to the analysis for each cell type. Cell types without donor or sample numbers were annotated but had insufficient samples for modelling. **(B)** Significant variables associated with variable cell type proportions. **(C)** CD8 T cells (cell type level 3) and CD8 Naive T cells (cell type level 4) decreased in relative abundance as the age of the donors increased while CD8 TEM cells (cell type level 4) increased. (**D**) Myeloid cells (cell type level 1) and specifically monocytes (cell type level 2) were more abundant in PBMC samples for donors with cancer. (**E**) CD4 Naive cells (cell type level 4) were observed at higher proportions for donors with larger genetic PC1 values corresponding to lowest values for donors most similar to African reference samples with continual increase in proportions from European ancestries to East Asian and Oceanian ancestries. **(F)** Distribution of gene expression variance explained by biological (age, sex, genetic ancestry, disease, donor) and technical (country of sample collection, multiplexing, cell vs nucleus, capture technology, dataset) variables across all genes and cell types, shown as violin plots with individual gene-level estimates overlaid. Residuals indicate unexplained variation in gene expression. **(G)** Validation of the variance decomposition approach using sex as a known ground truth. Sex-specific genes in the non-pseudoautosomal regions of the X chromosome (*XIST*) and the non-PAR Y chromosome exhibit substantially greater sex-specific variance than non-sex-specific X-linked, autosomal, and pseudoautosomal region genes, confirming the method’s sensitivity and specificity. **(H)** Cosine similarity matrix of per-gene ancestry-explained variance vectors across cell types and lineages, revealing clusters of genes with concordant ancestry effects across multiple cell populations. **(I)** Hierarchical representation of ancestry-explained variance for *SNORD3B-2* across cell type levels, illustrating how the ancestry effect on this gene is enriched in classical monocytes (MonoC) and detectable at progressively broader lineage levels. Node size reflects the proportion of variance in genetic ancestry explained at each level of the cell type hierarchy, a lack of circles denotes the gene is not expressed in those cell types. **(J)** Corrected expression (log2 CPM) of *SNORD3B-2* plotted against genetic ancestry principal component 2 (PC2), stratified by cell type level (Myeloid, Mono, MonoC). Points are coloured by inferred reference ancestry, demonstrating a continuous relationship between genetic ancestry and expression consistent with previous reports of ethnicity-associated variation in CD14 monocytes. **(K)** Weighted gene expression of *SNORD3B-2* projected onto the genetic ancestry PC space (PC2 × PC3) at successive levels of cell type resolution (reference, Myeloid, Mono, MonoC), showing progressive enrichment of the ancestry-expression association at finer cell type resolution.

We first assessed the impact of technical and biological factors on cell type abundance using a Dirichlet multinomial framework to account for proportional changes that affect the abundance of other cell types. This identified 51 cell types impacted by biological variables (**Figure 4B**). Multiple T cell populations demonstrated differential abundance across age. Consistent with previous studies, naive CD4 and CD8 T cells as well as unconventional T cells including MAIT and gdT were less abundant in older donors while CD4 CTL, CD4 TCM and CD8 TEM were more abundant in older donors^30–32^. While CD8 T cells decreased in older adults, this is largely driven by CD8 naive T cells and is tempered by an increase in CD8 TEM cells (**Figure 4C**). Myeloid lineages were the most differentially abundant with higher proportions across diseases (**Figure 4B**) as exemplified by a 8.3% increase in myeloid cells (broadest cell type category) and 7.4% increase in monocytes for donors with cancer (**Figure 4D**), consistent with previous reports^33^.

CD4 T cell subsets were most differentially abundant across genetic ancestries, with CD4 naive T cells demonstrating lower abundance in donors most similar to African ancestries and highest abundance in donors most similar to East Asian ancestries (**Figure 4E**). CD4 naive T cells were previously reported to be higher abundance in donors from European compared to Hispanic or African ethnicities^34^. Our results demonstrate the importance of multi-ancestry studies and the need for more diverse representation across single-cell studies.

To systematically quantify the contributions of biological and technical variables to gene expression variation, we applied a variance-decomposition framework across all genes and cell types (**Supplementary Table 5**). Across biological variables, donor identity explained the greatest number of genes (10,734 genes) with greater than 1% variance, followed by disease status (10,028 genes), genetic ancestry (8,263 genes), age (3,178 genes), and sex (1,864 genes) (**Figure 4D** and **Supplementary Figure 7**). Among technical variables, the dataset of origin and capture technology were the dominant sources of variation, consistent with known batch effects in large-scale single-cell integration^19,20^. Notably, consistent with previous findings in bulk RNA-seq from the Genotype-Tissue Expression Study^35^, genetic ancestry explained substantially more variance in gene expression than either age or sex, on average, underscoring its importance as a biological covariate in transcriptomic analyses.

To validate the variance decomposition approach, we examined the behaviour of genes with known sex-specific expression patterns (**Figure 4E** and **Supplementary Figure 8**). As expected, genes located in the non-pseudoautosomal regions (non-PAR) of the X chromosome, including *XIST*, and non-PAR Y chromosome genes exhibited markedly higher variance explained by sex compared to autosomal genes, non-sex-specific X-linked genes, and pseudoautosomal region genes. This confirms that the decomposition framework accurately recovers ground-truth biological signals, providing confidence in the ancestry-level estimates.

We next examined whether genes influenced by genetic ancestry displayed consistent patterns across cell types and lineages. Pairwise cosine similarity of per-gene ancestry-explained variance vectors revealed 16 clusters of genes with broadly concordant ancestry effects across multiple cell populations, alongside a distinct sets of genes with highly cell-type-restricted patterns (**Figure 4F** and **Supplementary Figure 9**). Genetic ancestry demonstrated patterns of gene expression similar to age and sex with more structured groups across cell types compared to disease or donor effects (**Supplementary Figure 10**). Consistent with this, 77% of genes with greater than 1% variance explained by genetic ancestry were detected in only a single cell type at the first level of resolution (L1), compared to 52% for disease and 34% for donor (**Supplementary Figure 11**). This indicates that ancestry-associated gene expression variation is substantially more cell-type-specific than other major sources of biological variation, with implications for the resolution at which ancestry effects can be detected and interpreted.

To illustrate this specificity, we examined *IFI44L*, an interferon-stimulated gene previously reported to show ancestry-associated expression differences implicated in lupus nephritis^36^. Across the cell type hierarchy, ancestry-explained variance for *IFI44L* in the classical monocyte lineage (Mono_C_) and the CD4 central memory T cell lineage (CD4 TCM) (**Figure 4G**).

Examining the relationship between *IFI44L* expression and genetic ancestry principal component 2 (PC2) confirmed a strong, continuous association (Pearson R^2^: ranging from -0.36 to -0.49) between genetic background and expression within MonoC and CD4 TCM lineage cells, with donors of different reference populations distributed along the expression gradient (**Figure 4J**). The finding that IFI44L is lowest expressed in donors with European ancestry and is highest in donors with African ancestries is consistent with previous IFI44L expression studies as well as increased prevalence of lupus nephritis in donors with African ancestries and intermediate prevalence in donors with Asian and Indigenous American ancestries with lowest prevalence in European ancestry individuals^36^.

Projecting *IFI44L* expression onto the genetic ancestry PC space across levels of cell type resolution further illustrated ancestry expression association specific to the MonoC and CD4 TCM lineages (**Figure 4I**). This association cannot be explained by any other variable captured with this data corpus (**Supplementary Figure 12**). Together, these results show that genetic ancestry shapes gene expression across PBMCs in a widespread and cell-type-specific manner that is relevant to disease, with both the magnitude and detectability of these effects depending on the resolution used to annotate cellular populations.

### Transcriptomic foundation models fail to recover genetic ancestry from single-cell expression data accurately

Having established that genetic ancestry exerts widespread and biologically meaningful effects on gene expression across PBMC cell types, we next asked whether this signal is recoverable in the latent representations learned by single-cell foundation models. If transcriptomic embeddings encoded sufficient ancestry-relevant information, they could provide a route to ancestry inference without requiring genotype data, a potentially valuable capability for studies lacking genomic information. To evaluate this, we assessed three embedding approaches: a highly variable gene (HVG) baseline, scVI^37^ pretrained on ∼43 million cells, and scGPT^38^ pretrained on ∼33 million cells, using linear probes trained to classify donors into four major ancestry groups (African-like, East Asian-like, European-like, and Indigenous American-like) in a donor-stratified cross-validation framework (**Figure 5A–E**).

**Figure 5.**
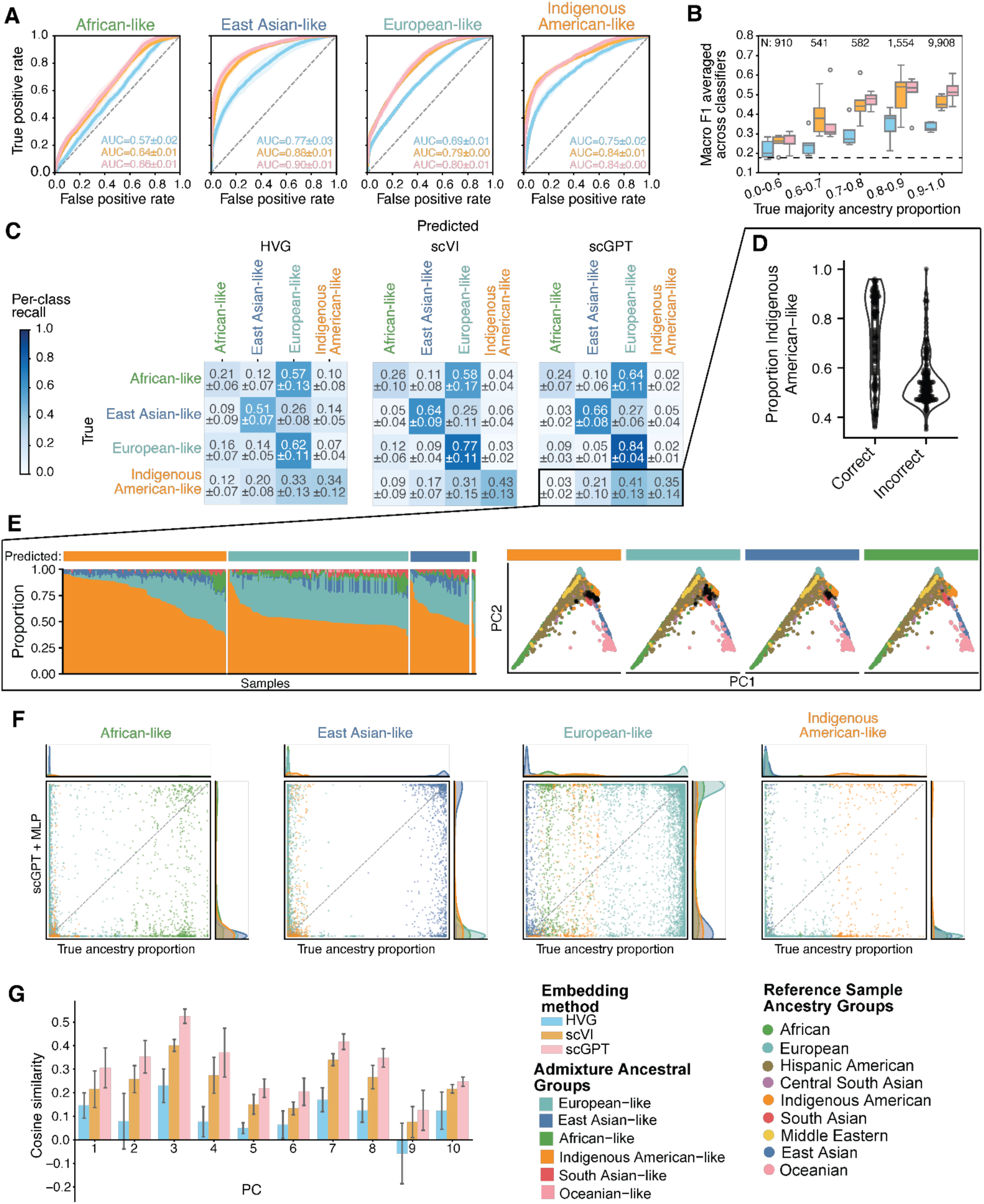
| Single-cell foundation models partly recover genetic ancestry information in an ununiform manner. **(A)** Per-ancestry one-versus-rest ROC curves for three embedding approaches (HVG baseline, scVI, and scGPT), with mean AUC and standard deviation averaged across three linear probes (Random Forest, MLP, and XGBoost), are shown for each ancestry group (African-like, East Asian-like, European-like, and Indigenous American-like). **(B)** Macro F1 score stratified by true majority ancestry proportion, averaged across linear probes within cross-validation fold, with sample counts per bin shown above. Dashed line indicates chance-level performance. **(C)** Confusion matrices for each embedding approach (HVG baseline, scVI, scGPT) averaged across three linear probes, showing mean classification proportions ± standard deviation. Row labels indicate true ancestry; column labels indicate predicted ancestry. **(D)** Correctly predicted Indigenous American-like donors had higher proportions of Indigenous American-like ancestry on average. (**E**) The admixture and genetic ancestry PCs for Indigenous American-like donors are different grouped by the foundation model predicted ancestry. (**F**) Prediction probabilities for each ancestral group using scGPT + MLP compared to scAncestry estimated admixture proportions (**G**) Cosine similarity between predicted and true genetic ancestry principal components across the first ten PCs, stratified by embedding approach, quantifying the degree to which model embeddings capture continuous population structure. AUC: Area Under the Curve; HVG: highly variable genes; MLP: Multilayer Perceptron; XGBoost: eXtreme Gradient Boosting; PC: principal component; ROC: Receiver Operating Characteristic; scVI: single-cell Variational Inference; scGPT: single-cell foundation model.

Across all approaches, scGPT achieved the highest classification performance, with AUC values ranging from 0.69 for African-like to 0.98 for European-like ancestry (**Figure 5A** and **Supplementary Figure 13**). However, performance was markedly uneven across ancestry groups and degraded substantially with increasing admixture. When stratified by majority ancestry proportion, all three approaches performed no better than chance for donors with a majority ancestry proportion below 0.65. Even when donors have high majority ancestry proportions above 0.9, misclassification remained frequent (**Figure 5B** and **Supplementary Figure 14**). This rapid degradation with admixture is particularly concerning, given that admixed individuals constitute a substantial fraction of global populations and are precisely the individuals for whom discrete ancestry labels are least appropriate.

Inspection of the confusion matrices revealed systematic and directionally consistent misclassification errors (**Figure 5C** and **Supplementary Figure 15**). scGPT notably misidentified a substantial proportion of African-like and Indigenous American-like donors as European-like, reflecting the overrepresentation of European-like ancestry individuals in both the training data of these foundation models and in the linear probe training set. scVI showed similar patterns, though with marginally reduced misclassification of donors with an Indigenous American-like profile. The HVG baseline, despite its simplicity, was competitive with, or even comparable to, scVI across several ancestry groups, suggesting that the additional representational capacity of deep learning embeddings does not straightforwardly translate into improved ancestry inference.

We further evaluated whether models could recover continuous admixture proportions rather than discrete ancestry labels, a more demanding but biologically meaningful task. Scatter plots of true versus predicted ancestry proportions using the best-performing scGPT-MLP (multi-layer perceptron) set-up showed poor concordance across all ancestry components, with broad dispersion along the diagonal and systematic compression of predictions toward intermediate values (**Figure 5F** and **Supplementary Figure 16**). This failure extended to the prediction of genetic ancestry principal components: cosine similarity between predicted and true PCs was low across the first ten components (**Figure 5G**), indicating that the continuous population structure captured by genetic data is not recoverable from transcriptomic embeddings at useful accuracy.

Taken together, these results demonstrate that current single-cell foundation models, despite being trained on tens of millions of cells, do not encode genetic ancestry with sufficient fidelity for reliable inference. Whether this reflects fundamental constraints on the ancestry information content of transcriptomic data, limitations in model architecture or in the diversity of the training corpus, or all of these factors, remains an open question. Crucially, these findings reinforce the need to directly measure genetic ancestry using genotype-based approaches, as we have done here with scAncestry, rather than relying on expression-based proxies. They also highlight an important limitation for the broader application of single-cell foundation models in population-level analyses: the underrepresentation of non-European donors in current training corpora is likely to compound these failures, producing models whose latent spaces disproportionately reflect European-like genetic backgrounds and are therefore less informative, and potentially misleading, for individuals of other ancestries.

## Discussion

Here we present the first systematic, cross-atlas characterisation of genetic ancestral diversity in human single-cell resources, encompassing more than 57 million cells from 15,185 samples across the Human Cell Atlas^13^, CZ CELLxGENE^21^, HTAN^15,16^, and HuBMAP^17^. To enable this, we developed scAncestry, a method that accurately infers genetic ancestry and admixture directly from single-cell sequencing data, recovering 18-fold more high-confidence variants than existing approaches while improving genotype accuracy from 89.9% to 98.7%. Importantly, because scAncestry operates on each sample independently, ancestry estimates are fully portable meaning they can be compared across technologies and institutions without sharing raw data, lowering barriers to multi-cohort collaboration. Together, these advances provide a scalable framework for ancestry annotation at an atlas scale and reveal pervasive and consequential gaps in how human genetic diversity is currently represented in single-cell resources.

The most striking finding of our atlas-level analysis is the overwhelming predominance of European-ancestry donors, who account for 76.6% of samples across all four consortia. This imbalance is not attributable to any single dataset or consortium; it is a consistent feature of the field as a whole. Critically, it has not improved over time; despite rapid growth in sample numbers between 2015 and 2025, the proportional representation of non-European-like ancestries has declined as datasets have expanded. This trajectory is concerning and suggests that, left unaltered, current data-generation practices will produce ever-larger atlases that are nonetheless increasingly skewed in their population coverage. The structural drivers of this imbalance, such as convenience sampling from well-resourced clinical centres, concentration of sequencing infrastructure in high-income countries, and funding mechanisms that favour accessible biospecimens, are well recognised in the genome-wide association study^9^ and stem cell literature^10,39^, and our results confirm that single-cell atlases are not immune to these pressures.

The consequences of this imbalance are not merely representational. Our analyses of peripheral blood mononuclear cells demonstrate that genetic ancestry is a major and pervasive determinant of gene expression variation, explaining more variance on average than either age or sex and affecting 8,263 genes with greater than 1% variance explained at one or more levels of cell-type resolution. This finding places genetic ancestry alongside disease status and donor identity as a primary biological covariate that must be accounted for in transcriptomic analyses, extending observations from bulk multi-tissue analyses^35^ to the single-cell level. Importantly, these effects are highly cell-type-specific: 77% of ancestry-associated genes were detectable in only a single cell type at the first level of resolution, compared to 52% for disease and 34% for donor identity. This specificity has a practical implication: ancestry effects are systematically attenuated when cells are analysed at coarse resolution, and may be missed entirely in studies that do not resolve fine-grained cell populations. This underscores the importance of granular cell type annotation for ancestry-aware transcriptomic analyses and raises the possibility that many ancestry-associated expression effects in other tissues and cell types remain undetected due to insufficient cellular resolution in existing studies.

Our analysis of *IFI44L*, a gene with previously reported ancestry-associated expression, illustrates that specific lineages may contribute to genetic ancestry-influenced gene expression regulation and contribute to disease susceptibility.

The cell-type specificity of ancestry effects also has implications for how single-cell atlases are used as reference resources. If reference expression profiles are predominantly derived from European-ancestry donors, as is currently the case, cell type classifiers, marker gene sets, and regulatory annotations built from these atlases may not generalise equally well across populations. This concern is most acute for cell types and tissues with the narrowest ancestral representation in the current resource, such as the eye, kidney, and pancreas, where the effective reference space may not capture the range of expression states present across global populations. Expanding ancestral diversity in these under-sampled tissues should be a priority for future atlas efforts.

Beyond cell type composition and gene expression, our results demonstrate that the feasibility of conducting ancestry-aware analyses is itself highly tissue-dependent. Blood, the most heavily sampled tissue, supports meaningful cross-population comparisons; tissues such as the eye offer little opportunity for such analyses, given their near-uniform European-ancestry sampling. This means that the biological value of genetic diversity in single-cell atlases is not evenly distributed; it accrues primarily to tissues that have already benefited from large-scale, diverse sampling, while the tissues with the fewest samples are also those for which ancestry-aware inference is least tractable. Breaking this cycle will require deliberate, targeted investment in under-sampled organ systems from diverse donor populations, rather than continued expansion of already well-sampled tissues.

A notable finding of our study is that current single-cell foundation models fail to reliably infer genetic ancestry from transcriptomic data. Despite being trained on tens of millions of cells, scGPT and scVI performed no better than chance for admixed individuals with majority ancestry proportions below 0.65, and showed systematic misclassification of African-like and Indigenous American-like donors as European-like, even among individuals with a high proportion from that align to a single reference population. This failure has two important interpretations. First, it reinforces the necessity of direct genetic ancestry inference; transcriptomic proxies are not a viable substitute, and studies that lack genetic information cannot assume that expression-based embeddings faithfully capture ancestry-relevant variation. Second, it implicates the composition of model training corpora as a likely contributor to these failures. Foundation models trained predominantly on European-like ancestry donors will develop latent representations that are disproportionately shaped by European-like genetic backgrounds, reducing their informativeness and potentially introducing systematic biases for individuals of other ancestries. As these models are increasingly applied in clinical and translational contexts, this is not a theoretical concern but a practical one with direct implications for equity in precision medicine.

Several limitations of the current study should be noted. Ancestry inference from single-cell data is constrained by the sparse, expression-dependent coverage of ancestry-informative variants. While scAncestry substantially outperforms existing tools, its accuracy remains slightly lower than that of WGS-based approaches, particularly in low-coverage samples and for populations with limited representation in reference panels. The reference panel itself, while globally diverse, is not uniformly distributed across all populations, and groups such as Indigenous Americans, Oceanians, and many African sub-populations remain underrepresented in publicly available WGS reference data. Expanding these reference panels will be essential to improve ancestry resolution for currently underrepresented groups. Additionally, while we focused our gene expression analyses on PBMCs, the tissue with the broadest ancestral representation, analogous analyses in other tissues remain to be performed as those resources become available.

Our findings have clear actionable implications for the field. Atlas initiatives should prioritise engaging with under-represented populations, particularly for tissues currently lacking non-European donors. Metadata standards should be updated to require systematic reporting of ancestry-relevant information, including both self-reported ethnicity and, where possible, genotype-derived ancestry estimates. Computational tools and reference resources, including cell type classifiers, eQTL maps, and foundation model training corpora, should be evaluated for ancestry bias and, where necessary, retrained or recalibrated on more diverse datasets. Encouragingly, these goals are already being pursued by the Human Cell Atlas Genetic Diversity Network, the CZI Ancestry Networks, and related initiatives, and the ancestry map we present here can serve as a baseline against which future progress can be measured.

In summary, we establish that genetic ancestral diversity is severely and consistently underrepresented in current human single-cell atlases, that genetic ancestry exerts widespread and cell-type-specific effects on gene expression that are not captured by current foundation models, and that direct genomic ancestry inference is both feasible at scale and necessary for equitable single-cell biology. The data resource and methods we provide here offer a practical foundation for addressing these gaps and for building single-cell atlases that reflect the full breadth of human genetic diversity.

## Methods

### Single-cell data

Single-cell samples included in this data corpus were identified in the Human Cell Atlas (HCA) Data Portal^13^, the Chan-Zuckerberg (CZ) CELLxGENE DISCOVER portal^21^, the Human Tumour Atlas Network (HTAN)^15,16^ and Human BioMolecular Atlas Program (HuBMAP)^17^. Single-cell data fastq files were procured from multiple sources: the Human Cell Atlas Data Portal^13^, Gene Expression Omnibus, Synapse, Tabula Sapiens Google Drive and ArrayExpress. All samples that had fastq files available in the Human Cell Atlas Data Portal^13^ (as of 15 November, 2024), HTAN^15,16^ Seven Bridges (as of 31 July, 2024), and HuBMAP^17^ (as of 16 January, 2025) were analysed. Additional samples on CZ CELLxGENE DISCOVER^21^ portal that were not available on the HCA Data Portal were also processed if a) fastq files were available on GEO, ArrayExpress or dbGaP and b) they were captured with 10x 3’ (925 samples), 10x 5’ (1,458 samples), 10x Visium (32 samples), 10x multiome (12 samples), Seq-well (13 samples) or Smart-seq2 (6 samples). Where necessary, access to managed data was requested and obtained. See **Supplementary Table 1** for a list of datasets and their access location.

### Single-cell alignment

All RNA data were aligned to GRCh38.p13 and GENCODE v43 and cell-by-feature matrices were generated. scRNA-seq was aligned using STARsolo (v2.7.10b) with scripts specific to each sequencing method (code provided on GitHub) and 10x Visium datasets were aligned with spaceranger (v2.1.1). 10X snATAC and 10X multiome ATAC were aligned to GRCh38 (refdata-cellranger-arc-GRCh38-2020-A-2.0.0 from 10X Genomics) using cellranger-atac (v2.1.0, ATAC) or cellranger-arc (v2.0.2, multiome). See the GitHub for the alignment scripts and commands

### Demultiplexing genetically multiplexed single-cell data

Pools of multiple samples from different donors were demultiplexed using reference-free Souporcell^40^ (v2.5) and/or Vireo^41^ (v0.5.8) implemented with Demuxafy^42^ (v3.0.0).

#### Vireo

Cellsnp-lite (v1.2.3)^22^ was used to call variants from pooled samples using Mode 1a. The --UMItag parameter was set to “None” for 10x snATAC samples and Smart-seq samples and “UB” for all other multiplexed samples. Variants with minor allele frequency > 10% (minMAF 0.1) and at least 20 unique molecular identifiers (UMIs, minCOUNT 20) were called. Variants were only called at known common variant locations. For ATAC samples, this was based on genome-wide variants > 5% minor allele frequency in 1000 Genomes^43^ and the Human Genome Diversity Project (HGDP)^44^. For single-cell RNA-seq data this was variants > 1% minor allele frequency overlapping gene bodies from 1000 Genomes^43^ and the HGDP^44^. Reference-free Vireo^33^ was applied with the number of donors in the pool indicated with the -N parameter using the cellsnp-lite^22^ variants identified.

#### Souporcell

Souporcell^40^ was run using the --common_variants flag to indicate the location of known common variants. The same reference variant locations used for cellsnp-lite variant calling before Vireo^45^ demultiplexing were used for Souporcell^40^. Genome remapping was skipped and --no_umi was used (‘True’) for 10x snATAC multiplexed pools. The number of donors multiplexed in each pool was indicated with the -k parameter.

#### Combining demultiplexing results and generating per-donor bams

The consensus of Vireo^45^ and Souporcell^40^ demultiplexing were used where possible. In cases where i) one software failed, ii) one software identified fewer donors than expected in the pool or iii) one software identified double the amount of doublets as the other software, the other software was used alone. Following barcode assignment based on the majority singlet annotation (as implemented in Demuxafy^42^), the final assignment was inspected to ensure that no donors were lost as a result of combining the results together. In cases where donors were lost due to combined barcode assignment, the method with more donors was used. If both methods identified the same number of donors, Souporcell^40^ was used. Souporcell^40^ and Vireo^45^ were combined to determine donor barcode assignments in 59% of multiplexed pools with Souporcell^40^ being used alone for 5% of pools and Vireo^45^ being used alone for 36% of pools.

The final result identified barcodes attributed to donors in the pool. The pooled bam containing barcodes from multiple donors was split into one bam per donor using sinto (v0.10.0, https://github.com/timoast/sinto) filterbarcodes command.

#### Donor to sample matching

Where possible, publicly available data indicating the barcodes from each donor pooled in multiplexed experiments was used to annotate donors for each demultiplexed sample. In general, the donor with the highest overlapping proportion of barcodes with each demultiplexed sample was annotated. This was optimised per dataset as each had different data structures and caveats (see GitHub scripts for each multiplexed dataset donor annotation).

### Doublet detection

Doublets were detected in single-cell RNA-seq samples using scds^46^ (v1.13.1) and scDblFinder^47^ (v1.18.0) as implemented in Demuxafy^42^ (v3.0.0) with default parameters. Doublet detection was not applied for Smart-seq, Smart-seq2 and Smart-like capture technologies where single-cells are sorted into separate wells significantly reducing doublet rates. In cases where both methods ran successfully, droplets were classified as doublets when both methods identified the droplet as a doublet. In cases where only one method completed successfully, those results were used. Scds^46^ and scDblFinder^47^ were combined to determine doublets in 95% of samples with scds^46^ being used alone for 3% of samples and scDblFinder^47^ being used alone for 2% of samples.

### Variant calling from single-cell data

#### Reference panel of variant locations

Variant locations identified in Trans-Omics for Precision Medicine (TOPMed)^48^ were used to establish a reference of variant locations for variant calling. We used the TOPMed Freeze 10b version which includes the high coverage version for 1000 Genomes Project^49^ and the Human Genome Diversity Project^44^. Multiallelic variants were split prior to downstream analyses.

#### Variant calling in single-cell samples

Aligned, single-cell reads with NM < 3 were removed before calling variants based on TOPMed Freeze 10b variant locations with cellsnp-lite (v1.2.3)^22^ from single-donor cram files using Mode 1b with minMAF 0 and minCOUNT 1 at locations in the TOPMed variant file. Variants were phased and imputed using GLIMPSE (v1)^23^ before removing low-quality variants (INFO < 0.2). Variants were pruned to remove variants with high concordance by retaining unlinked variants in the International Genome Sample Resource (IGSR)^50^ for each donor using PLINK2^24^ with a sliding window of 50 variants, a step size of 5 variants, and an r² threshold of 0.5, retaining only variants with pairwise r² < 0.5 for downstream analysis (--indep-pairwise 50 5 0.5).

### Reference whole-genome sequencing datasets

The reference dataset included publicly available and controlled access whole-genome sequencing data (1000 Genomes^43^, the HGDP^44^, the Genome-Wide Association Study of Adiposity in Samoans^51^, the Rare Variants for Hypertension in Taiwan Chinese study [THRV]^52^, the Hispanic Community Health Study/Study of Latinos [HCHS/SOL]^53^ and the Peruvian Genome Project [PGP]^54^). These data were collected from individuals across the globe (**Supplementary Figure 17A**). Donors from datasets included in the TOPMed consortium^48^ (1000 Genomes^43^, HGDP^55^, the Genome-Wide Association Study of Adiposity in Samoans^51^, THRV^52^, and HCHS/SOL^56^) were extracted from the TOPMed Freeze 10b version. This version included several cohorts that were jointly called following recommendations of the TOPMed Variant Calling Pipeline (https://github.com/statgen/topmed_variant_calling). Variant calling for the PGP followed the 1000 Genomes pipeline^49^. Quality control of sequence reads was performed with fastp^57^ before aligning to GRCh38 using bwa^58^. Read duplicates and base quality score recalibration was carried out with samtools^59^ and GATK^60^ (v4.2.6) before calling variants with GATK^60^. Only variants with PASS in the FILTER column were retained and variants with depth (DP) < 10 or genotype quality (GQ) < 20 were converted to missing data using bcftools^59^ (v1.15.1). The PGP^54^ variants were then merged with the extracted donors from TOPMed Freeze 10b. Donors in the reference panel were filtered for non-related donors using kinship coefficients inferred by PC-Relate^45^. NATORA^46^ was used to identify and remove individuals with the highest levels of relatedness while retaining the largest number of donors using node degree centrality metric. A second-degree relatedness threshold was applied.

### Admixture inference

#### Generating the reference for admixture inference from diverse whole-genome sequencing samples

Variants were then filtered using a minor allele frequency threshold of 0.01 (1%) followed by pruning for unlinked variants with PLINK2^24^ with a sliding window of 50 variants, a step size of 10 variants, and an r² threshold of 0.1, retaining only variants with pairwise *r²* < 0.5 for downstream analysis (--indep-pairwise 50 10 0.1). Genetic clustering was carried out using ADMIXTURE^61^. Donors in the Indigenous American cluster were only retained if they had >90% of their ancestry from the Indigenous American ancestry cluster. Donors from Bengali in Bangladesh (BEB) from the 1000 Genomes Project^43^ were removed due to a high proportion of their genome being attributed to the East Asian ancestry cluster. This resulted in six reference populations (**Supplementary Figure 17B**) for quantifying allele frequency for all variants in each continental ancestry cluster to be used for admixture inference.

#### Sample variant preparation for admixture inference

Unlinked variants were converted from genotype probabilities to genotype likelihoods using bcftools (v1.20)^59^ +tag2tag function (--GP-to-GL) before converting to beagle genotype likelihood files with a modified version of vcf2beagle.pl from the University of Michigan GotCloud software (see GitHub scripts).

#### Single-cell admixture inference

Genetic ancestral admixture proportions for each sample were determined by applying an EM algorithm to infer the proportion of ancestry in the sample most similar to each reference population using genotype likelihoods as implemented in fastNGSadmix^26^. Admixture was assessed for samples with at least 15,000 unlinked variants, 4% reads mapped, 15 median UMIs per cell, 20 median features per cell and 20 barcodes.

### Principal component ancestry inference

#### Generating the reference for genetic principal components from diverse whole-genome sequencing samples

Biallelic variants with a minor allele frequency threshold > 0.01 (1%) with PLINK2^24^ in unrelated donors were retained for principal components. Principal component coordinates were generated using TRACE^25^ across 10 principal components (**Supplementary Figure 17C**).

#### Sample variant preparation for PC inference

Unlinked variants with a reference allele frequency > 0.001 in IGSR^33^ were retained for principal components analysis for each sample.

#### Single-cell principal component inference

Genetic ancestral principal components were established for the reference data (**Supplementary Figure 4A**). Each single-cell sample was projected into that reference space using Procrustes projection implemented in TRACE^25^. Samples with at least 20,000 variants overlapping the reference dataset, 7% of reads mapped and a Procrustes similarity of 0.991 (t) were considered high quality for principal component estimates and retained for downstream analyses.

### Monopogen variant calling and genetic ancestry inference

Monopogen v1.0.0 was used for variant calling and genetic ancestry inference from single-cell data. Variants overlapping the reference panel were retained before pruning for unlinked variants (--indep-pairwise 50 5 0.5). Genotype probabilities were converted to genotype likelihoods using bcftools^59^ +tag2tag with the --GP-to-GL flag for admixture estimation using fastNGSadmix^26^.

### Sample genetic similarity

To identify duplicate donors across datasets, we computed a sample similarity score based on genotype differences between pairs of samples. For each pair of samples, we compared the average genotype differences at each locus. The difference across loci (1D*_loci_*) was calculated as:

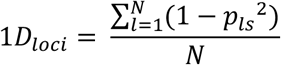

Where *p_ls_* is the proportion of the *s*^th^ genotype at locus *l*, and *N* is the number of loci

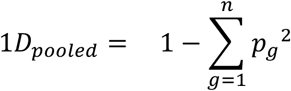

Where *p*_g_ is the proportion each genotype category (homozygous reference, heterozygous, homozygous alternate) found across all loci of both samples. When combined, 1D*_loci_* and 1D*_pooled_* are used to estimate sample similarity:

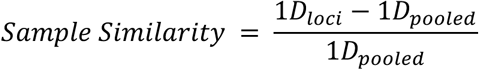

With this approach, paired samples from similar donors have lower complexity resulting in lower values and identical samples should have *Sample Similarity* = 1 assuming no genotype errors. As the two samples diverge, *Sample Similarity* decreases. This identified 181 sample swaps (1.2% of samples) and allowed us to standardise labelling for 346 samples from the same donor (2.3% of samples). This was supported by a 14% mismatch between reported and predicted sex for sample swaps, compared to just 2.8% for samples not identified as swapped.

### Sex inference

Donor sex was predicted from single-cell RNA-seq data using a LASSO logistic regression model trained on bulk RNA-seq data from the Genotype-Tissue Expression (GTEx) project, following the approach described by the SexChrLab Sex Inference pipeline (https://github.com/SexChrLab/SexInference). Training data consisted of pseudobulk expression profiles for six sex-informative genes located in the non-pseudoautosomal regions (non-PAR) of the X and Y chromosomes: *XIST*, *EIF1AY*, *KDM5D*, *UTY*, *DDX3Y*, and *RPS4Y1*. Gene coordinates were defined using GENCODE v43 annotations (GRCh38.p13).

The model was trained using the glmnet package in R, with binomial LASSO regression (α = 1) and the optimal regularisation parameter (λ) selected by 10-fold cross-validation to minimise binomial deviance. The data were partitioned into 80% training and 20% held-out test sets (seed = 123), and model performance was evaluated on the test set by comparing predicted to known sex labels.

To predict donor sex from single-cell data, gene expression counts were aggregated into a pseudobulk profile per sample by summing counts across all cells. Expression values for the six sex-informative genes were extracted and supplied to the trained model.

Predicted probabilities were generated using the logit link scale, with donors annotated as female (XX) if the predicted probability exceeded 0.98, and male (XY) if the predicted probability was less than 0.971 (**Supplementary Figure 2**). Predictions were compared against donor sex metadata recorded where available (**Supplementary Figure 2**). Sex prediction was not possible for (11.5%) of the samples, mostly due to low-quality samples (**Supplementary Figure 2**). If multiple samples from the same donor (as confirmed with genetic sample similarity, see the Sample genetic similarity methods section) had different sex annotations (1% of donors), the majority sex prediction was used for all samples. In cases where this was a tie, the provided donor sex was used for the final annotation. For samples where sex prediction failed, the provided donor sex was used, resulting in 95.9% of samples with sex annotations.

### Donor metadata curation

Sex, sample type (tissue, cell line or organoid), cell/tissue type, sample collection site, self-reported ethnicity, developmental stage, disease, whether the sample is from a tumor (TRUE/FALSE) and whether the sample is stem cell derived (TRUE/FALSE) were curated for each donor using information provided on the data repositories and in the publications for each dataset. Where possible, we leveraged existing ontologies to standardise labels across curators using the Ontology Lookup Service^62^. Cell/tissue type was curated using the Cell Ontology (2025-02-13) and Uberon cross-species anatomical ontology (2025-01-15) using descendants of “anatomical entities”. Self-reported ethnicity/race was annotated with Human Ancestry Ontology (2024-08-19) using descendants of “ethnicity category” and developmental stage was annotated with the Human Developmental Stages Ontology (2025-01-23) using descendants of “life cycle”. Disease was annotated with the Mondo Disease Ontology.

### PBMC cell type annotation

Cell type annotation was done using Celltypist^63^ (v1.7.1). using the Azimuth Human PBMC reference^64^. This reference was converted to a Celltypist-compatible .pkl file using celltypist.train() function before use. The ‘majority_voting’ option was set to TRUE. Specific cell type labels were grouped into four resolution levels **(Supplementary Table 6**).

### Variables impacting PBMC cell type proportions

Variables impacting cell type proportions were modeled as a function of cell type proportion using a Dirichlet multinomial model. Variables with confidence intervals not overlapping 0 were considered significant contributors to cell type proportion variation.

### Variables impacting PBMC gene expression

The impact of variables on gene expression variation was measured using a precision-weighted linear model on library-corrected pseudo-bulked samples per cell type implemented with dreamlet^65^. Gene expression variance was estimated at each of the four levels of cell type. Sex-specific genes were defined as Y chromosome genes in non-PAR regions (genes between chrY:2781479-56887903 on GRCh38) and *XIST*. Non sex-specific genes were defined as X chromosome genes between basepairs 2,781,479 and 155,701,383 on GRCh38.

### Genetic ancestry admixture prediction using linear probing on transcriptomic ML models

Genetic ancestry admixture prediction was set up using three different linear probes trained on zero-shot embeddings generated from a forward pass through the frozen weights of scGPT^38^ (v0.2.4) and scVI^37^ (v1.1.6.post2). A naive non-deep learning approach was defined through a highly variable gene (HVG) baseline. We removed cells with fewer than 200 detected genes and samples with fewer than 10 cells. The top 2,000 HVGs per sample were used directly as the embeddings in the HVG baseline. For scVI^37^, we matched the sample genes to the 8,000-gene dimension using a zero-padding strategy for missing genes. For scGPT^38^, we used the top 5,000 sample-level HVGs tokenised against the scGPT^38^ gene-symbol vocabulary. The scGPT^38^ gene-symbol vocabulary embeddings-cell embedding for scVI^37^ and scGPT^38^ were generated using forward passes from the weights of the scVI^37^ checkpoint pretrained on ∼43 million human single cells from CELLxGENE Census (v2024-07-01), and the scGPT^38^ checkpoint pretrained on ∼33 million cells from the public release (1.1.6.post2). Per-sample embeddings were then generated by averaging the embeddings across all cells within each sample, a ‘pseudobulking’ step widely used in single-cell data analysis^66^. This resulted in 13,499 x 3 total sample embeddings, one per-sample embedding from HVG baseline, scVI^37^ and scGPT^38^. We removed samples with the largest contribution to their genetic ancestry from rare ancestries (South Asian and Oceanian), so that the linear classification task is to classify samples into four ancestry labels: African, East Asian, European, and Indigenous American. Three linear probes (Random Forest, MLP, and XGBoost) were each trained in a 5-fold cross-validation scheme, stratified by donors to ensure that samples from the same donor are only seen in either training or in evaluation (**Supplementary Table 7**).

## Resource Availability

scAncestry is available on Github (https://github.com/powellgenomicslab/scancestry). Code used for all analyses in this manuscript is available on Github (https://github.com/powellgenomicslab/scancestry_publication_scripts).

1000 Genomes^43^ and the Human Genome Diversity Project^44^ whole-genome sequencing data are publicly available on IGSR^50^. The Rare Variants for Hypertension in Taiwan Chinese^52^, Genome-Wide Association Study of Adiposity in Samoans^51^ and Hispanic Community Health Study/Study of Latino^56^ whole-genome sequencing data are available from dbGaP (dbGaP Study Accessions: phs001387, phs000914 and phs000810). The Peruvian Genome Project^54^ whole-genome sequencing data are available on the European Genome-phenome Archive (accession number: EGAS00001008264). Genetic ancestry estimates and associated meta data will be made available upon publication via dbGaP.

## Author Contributions

JEP and DRN conceived and designed the project with advice and input from co-authors. DRN and EC processed the data. GO established and executed the genetic similarity and PBMC cell type annotation analyses. DRN, GO, EC, SM and KS curated sample metadata. EC and HLH designed the machine learning ancestry prediction analysis framework. HLH carried out machine learning analyses. VB executed reference dataset variant calling and quality control. BB built the scAncestry package. DRN carried out all other analyses. JEP and DRN wrote the manuscript. All authors reviewed the manuscript and provided critical input.

## Acknowledgements

We would like to acknowledge the The Samoan Obesity, Lifestyle and Genetic Adaptations (OLaGA) Study Group for providing whole-genome sequencing data from Samoan individuals to be used in the reference. This work was supported by a Chan Zuckerberg Initiative Discovery Grant (DI3-0000000328). J.E.P has been supported by National Health and Medical Research Council (NHMRC) Investigator grants GNT1175781, GNT2034556.

## Notes

### Competing Interest Statement

S.G has grants from Pfizer Inc., GSK, Advenchen Laboratories Inc

