## Supplementary Figures for "Genetic Ancestry Annotation of Single Cell Atlases Identifies Underrepresented Populations"

Drew R Neavin d.neavin@garvan.org.au

Joseph E Powell j.powell@garvan.org.au

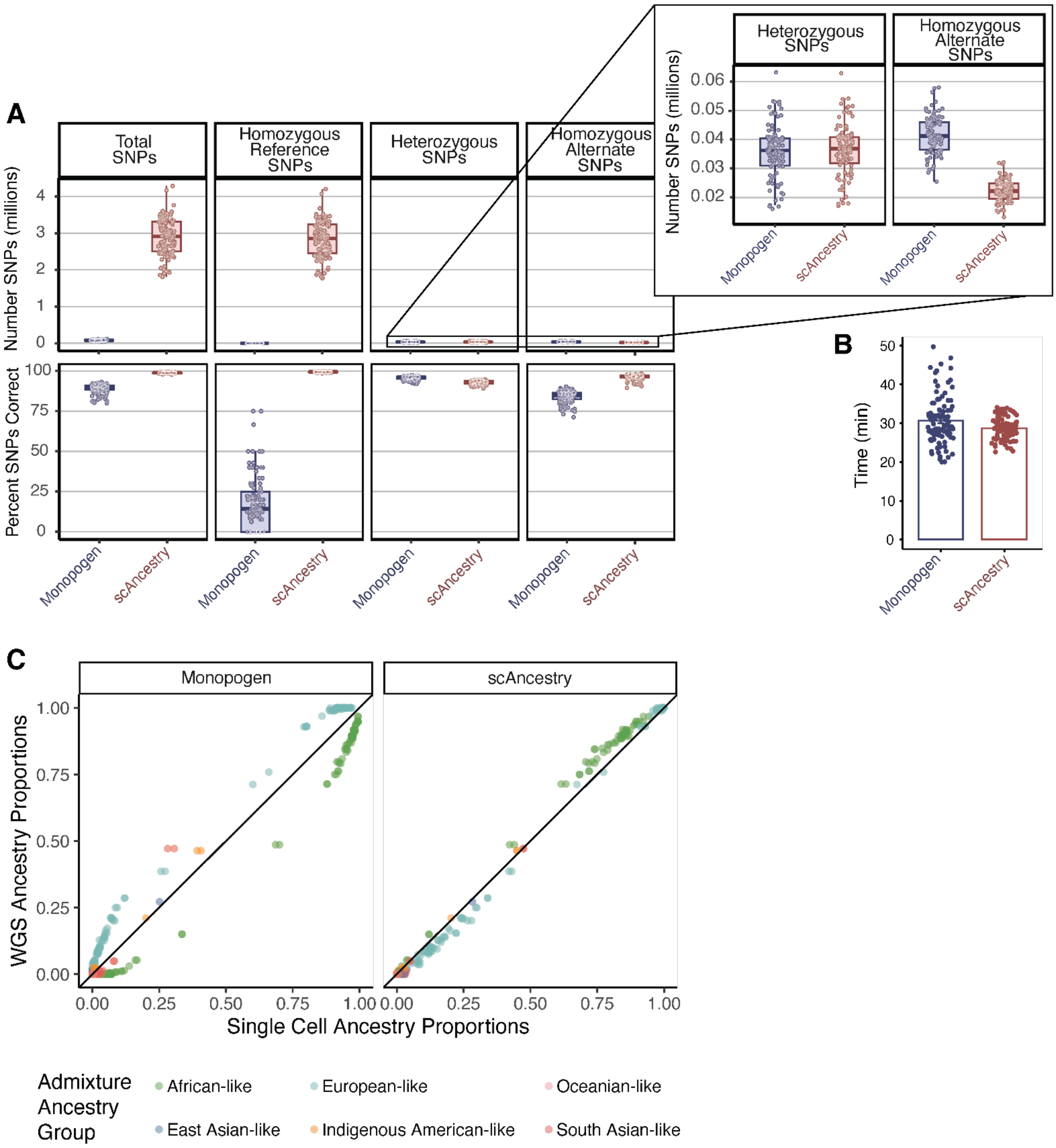



**Supplementary Figure 1 | scAncestry performance compared to *Monopogen*.** (**A**) *scAncestry*’s variant calling framework calls 18-fold more variants on average compared to *Monopogen* when applied to the scRNA-seq samples from Randolph *et al.,* largely due to calling homozygous reference variants. *scAncestry* identifies similar numbers of heterozygous variants but fewer homozygous variants. However, *scAncestry* variant calling is more accurate (98.7%) than *Monopogen (89.9%),* including an 84.7% increase in homozygous reference variants and a 11.75% increase in homozygous alternate variants, but a 2.84% decrease in heterozygous variants for *scAncestry* compared to *Monopogen*. (**B**) Variant calling with *scAncestry* is comparable to *Monopogen* while calling 18-fold more variants. (**C**) *scAncestry* genetic ancestry estimation is more consistent with gold-standard whole-genome sequencing than *Monopogen*. WGS: whole-genome sequencing, SNP: single nucleotide polymorphism.

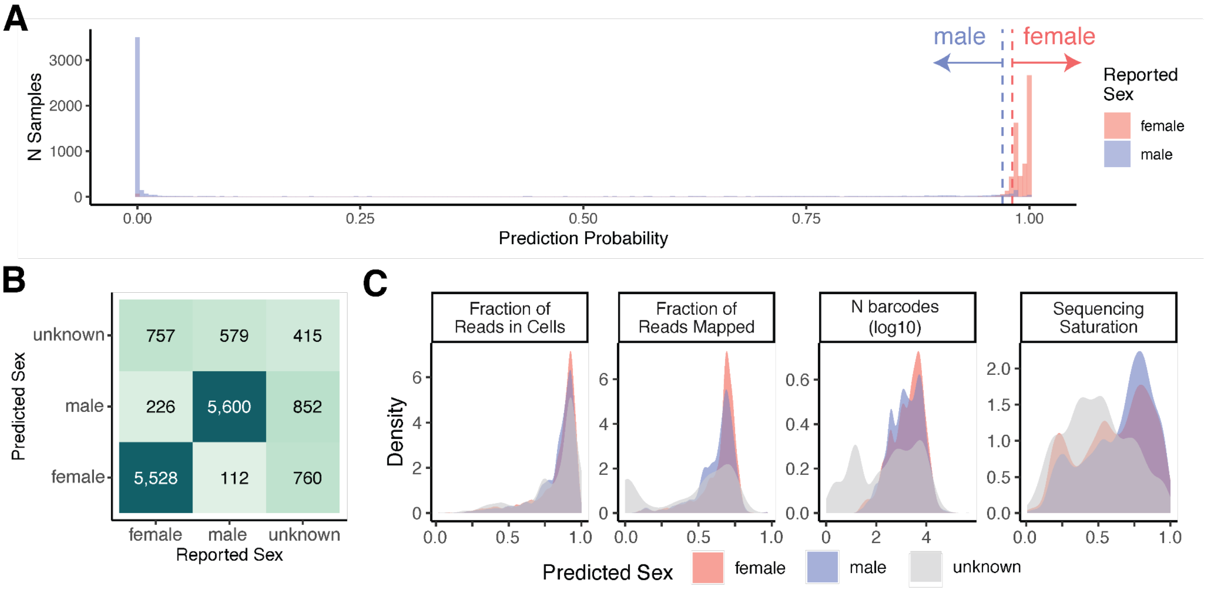


**Supplementary Figure 2 | Sex annotation.** (**A**) Histogram of sex prediction probability. Samples with a prediction probability < 0.971 were annotated as male predicted sex and those with a prediction probability > 0.98 were annotated as female predicted sex. Samples with a prediction probability between 0.971 and 0.988 were annotated as unknown predicted sex. (**B**) 97% of predicted sex annotations were consistent with reported sex. (**C**) Samples with unknown predicted sex (grey) were lower quality samples than those predicted to be male (blue) or female (red) across multiple quality control metrics.

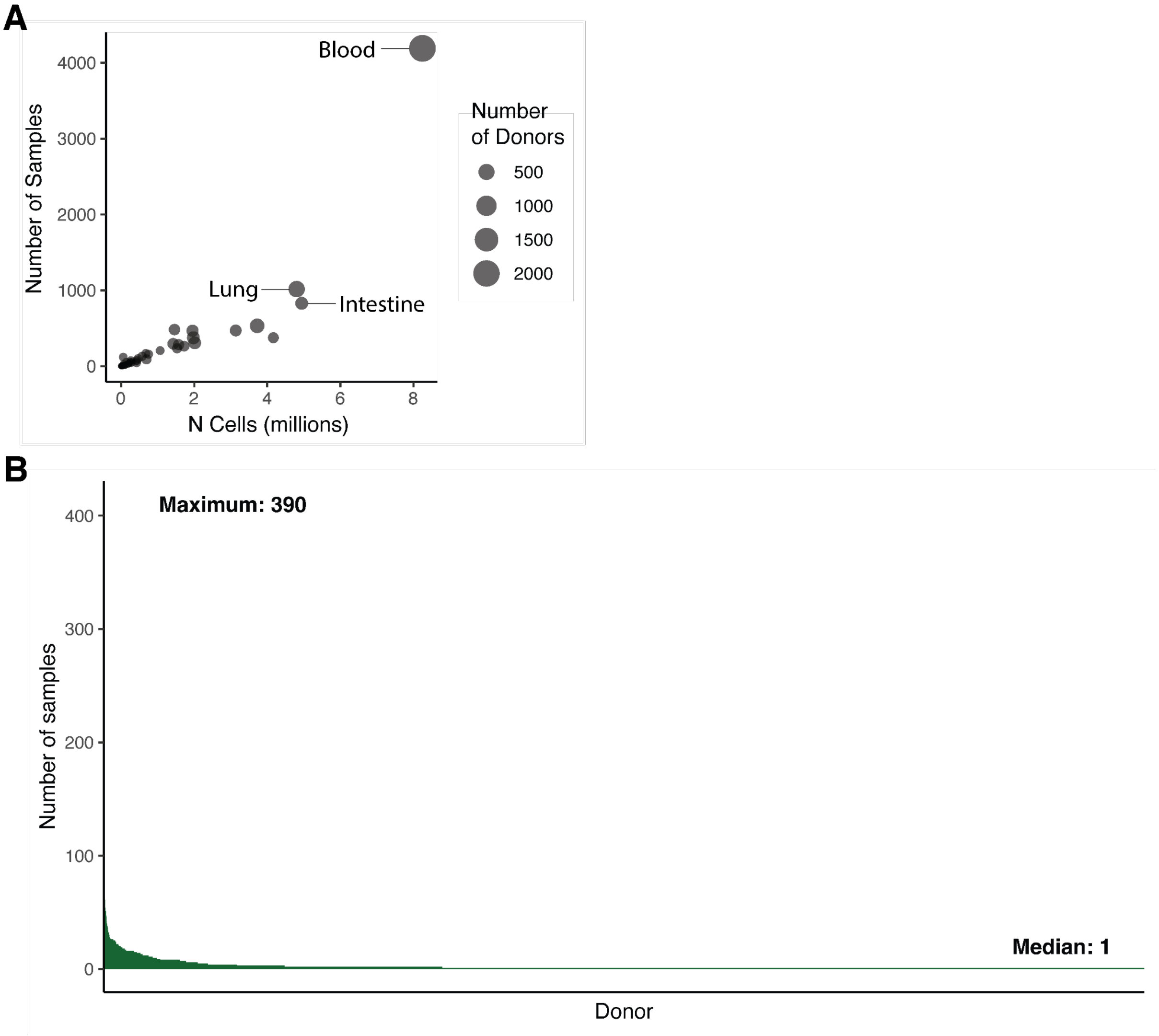


**Supplementary Figure 3 | Single-cell corpus sample and donor distributions.** (**A**) Most tissues demonstrated a linear relationship between the number of samples and number of cells captured with ~5,495 cells per sample ranging from 382 cells per sample (Salivary gland) to 19,739 cells per sample. Blood has 1,968 cells per sample. (**B**) Most donors in this single-cell data corpus have 1 sample (67% of donors) but range up to 390 samples for one donor from Tabula Sapiens.

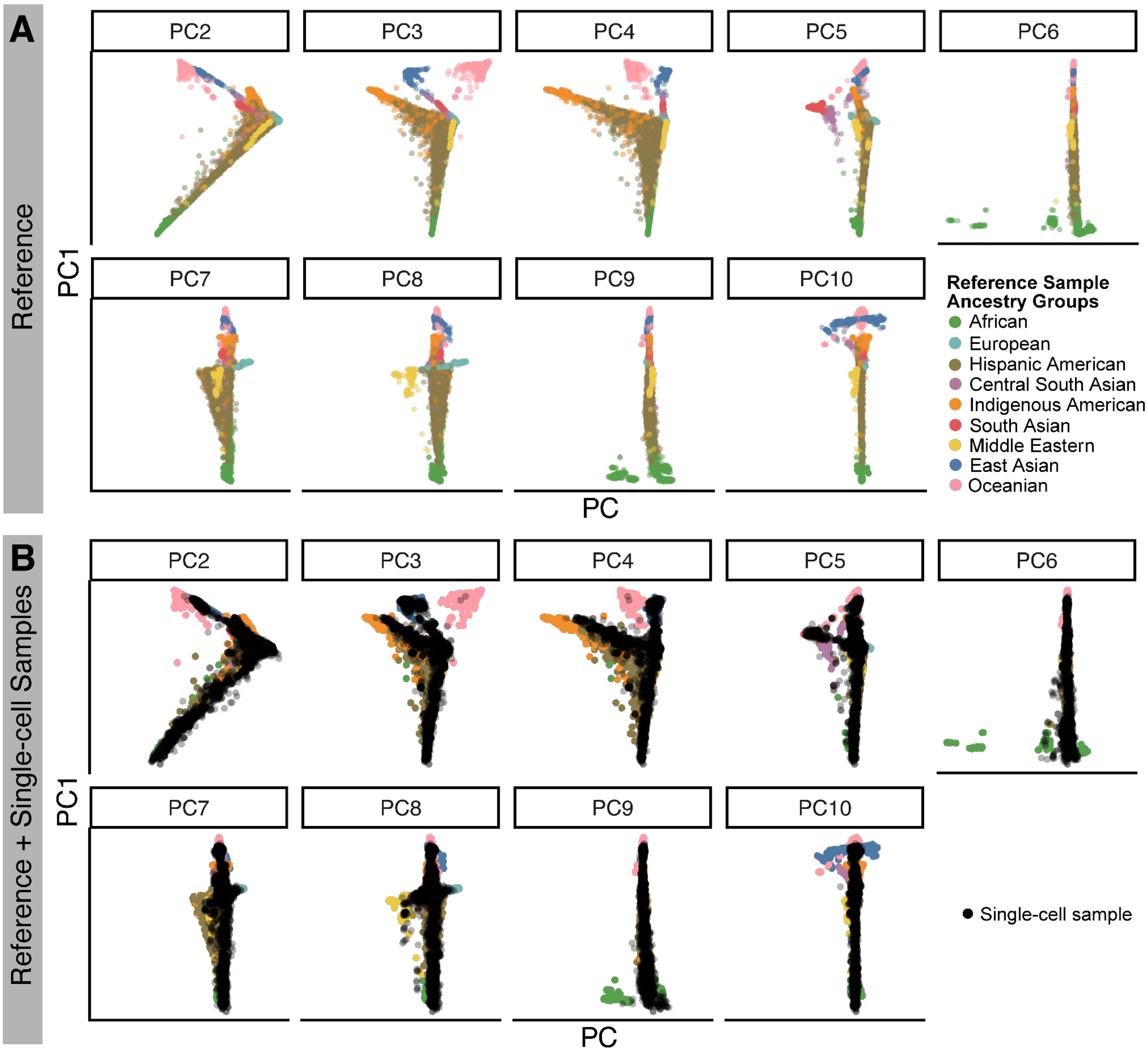


**Supplementary Figure 4 | Single-cell genetic principal components across all 10 PCs.** (**A**) PCs two to 10 vs PC1 demonstrate variation across population groups (**B**) Single-cell samples demonstrate samples collected across diverse ancestries across most PCs with some notable exceptions including few samples overlapping the Oceanian and Indigenous American reference samples, in PCs 3 and 4, few samples spanning African diversity captured in PCs 6 and 19 and the diversity across East Asian ancestries not captured in the single-cell samples. PC: principal component.

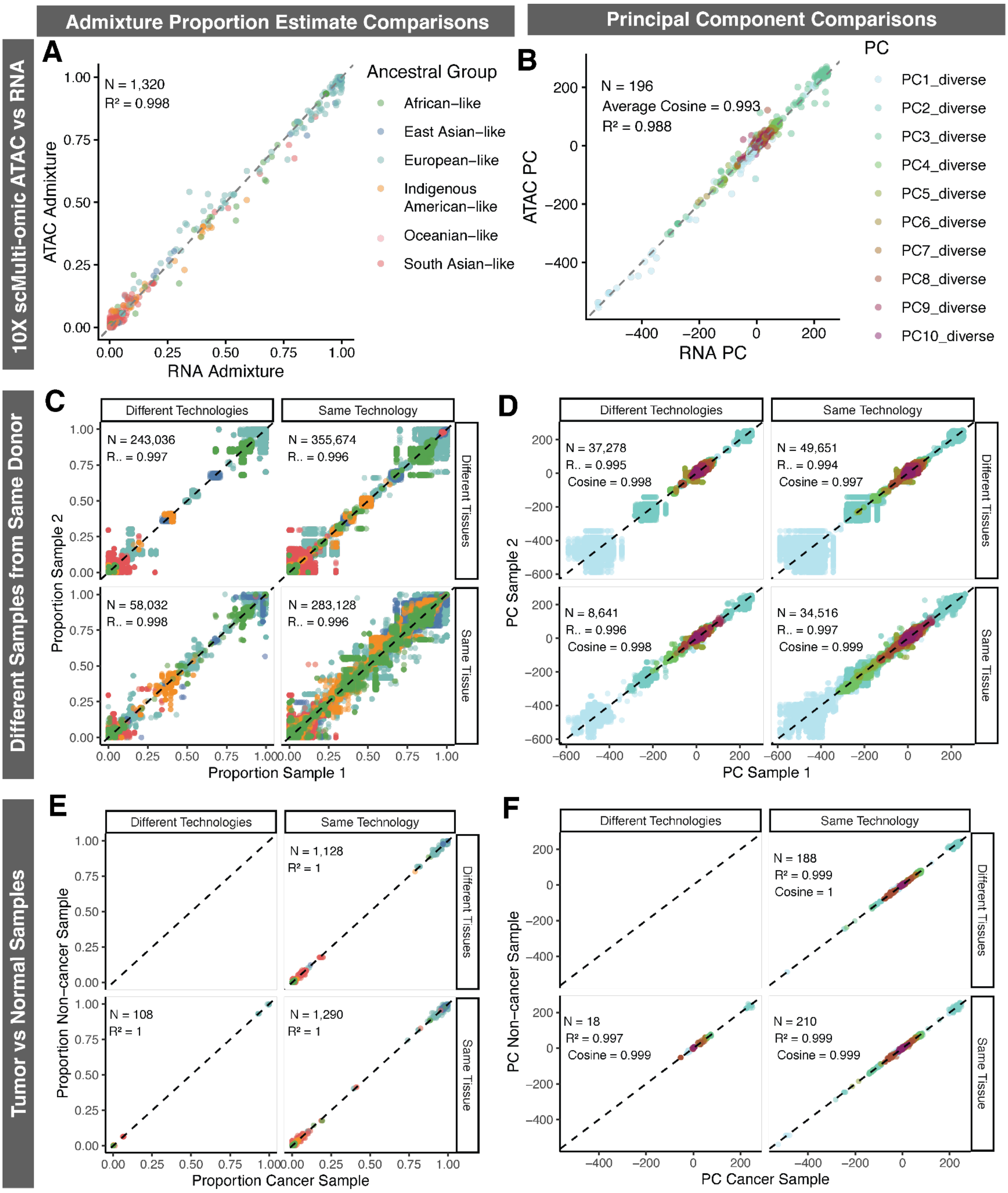


**Supplementary Figure 5 | Comparison of ancestry predictions between two estimates for the same donor.** (**A-B**) RNA and ATAC ancestry estimates for samples processed by 10X multi-ome capture demonstrate high consistency for both admixture (**A**) and PCs (**B**). (**C-D**) Genetic ancestry estimates for samples processed separately from the same donor show high consistency across technologies and tissues for admixture (**C**) and PCs (**D**). (**E-F**) Genetic ancestry estimates are reliable in tumor samples compared to paired non-tumor samples from the same donor for admixture (**E**) and PC (**F**) estimates. PC: principal component.

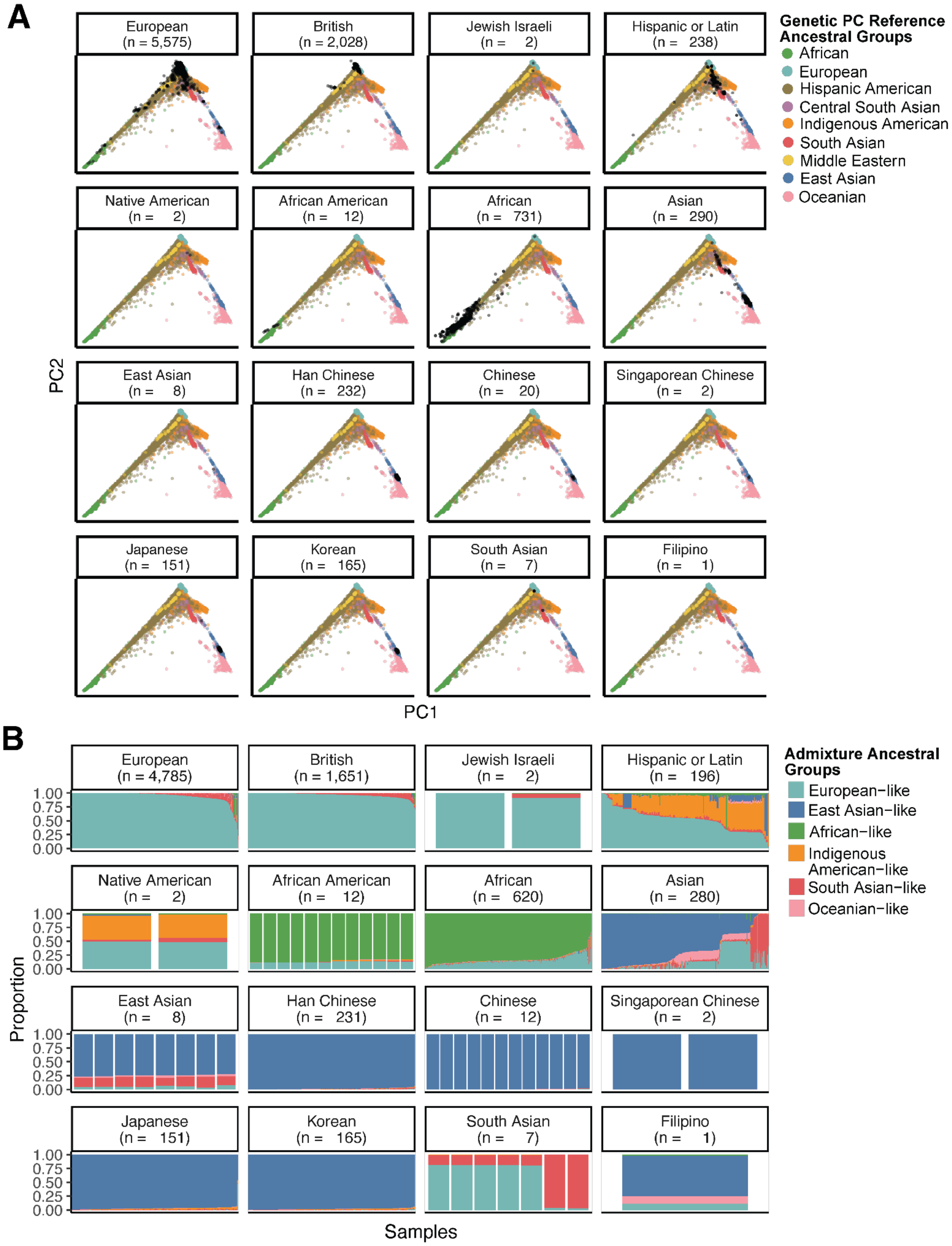


**Supplementary Figure 6 | Genetic ancestry of samples compared to self-identified ethnicity categories.** Genetic ancestry estimates are variable for individuals that self-identify as the same ethnicity for genetic principal components (**A**) and genetic admixture (**B**).

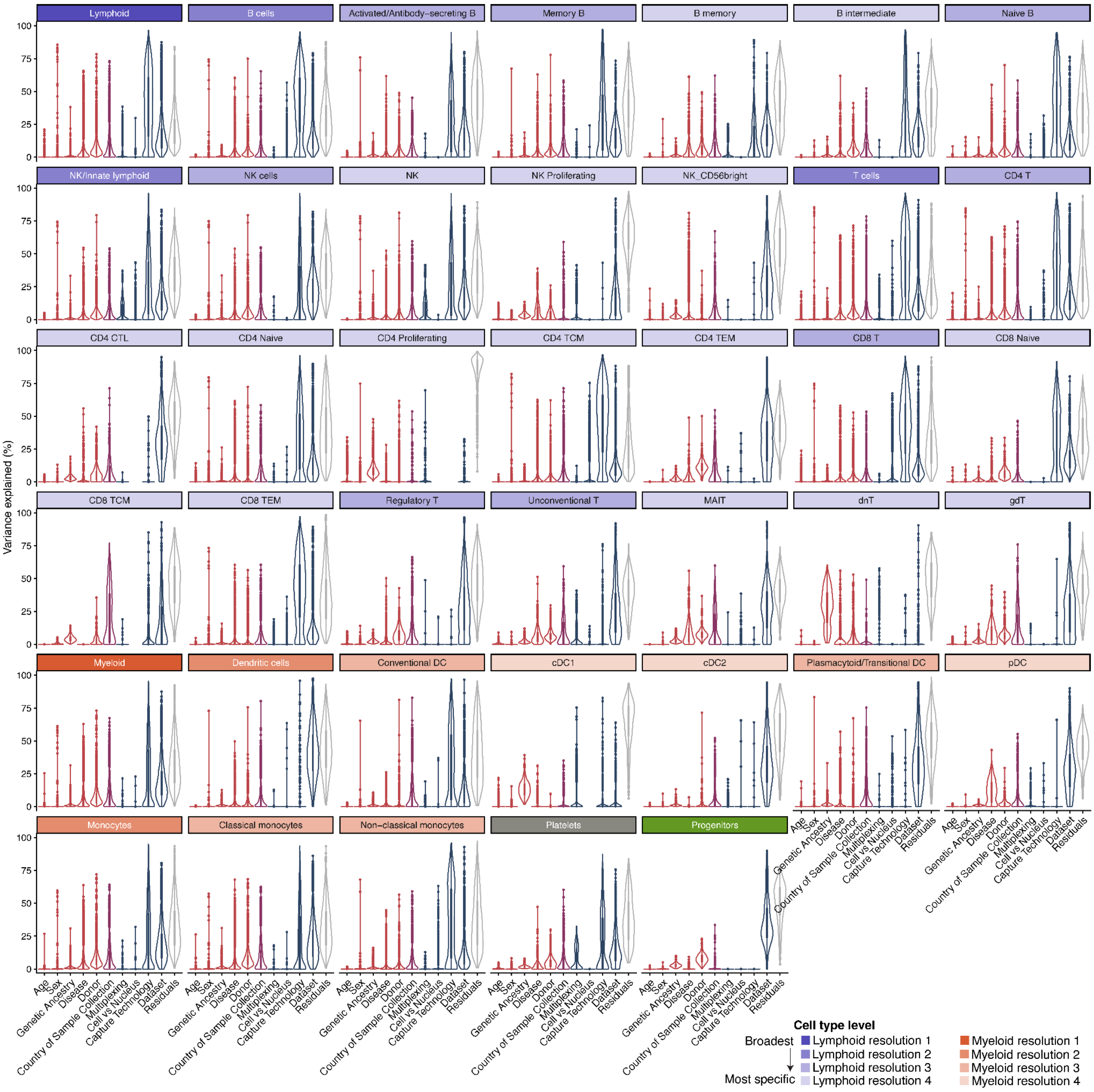


**Supplementary Figure 7 | The distribution of variance explained for biological and technical variables across cell types and lineages.** Different cell types demonstrate variable gene variance explained impacted by different biological (red) and technical variables (blue).

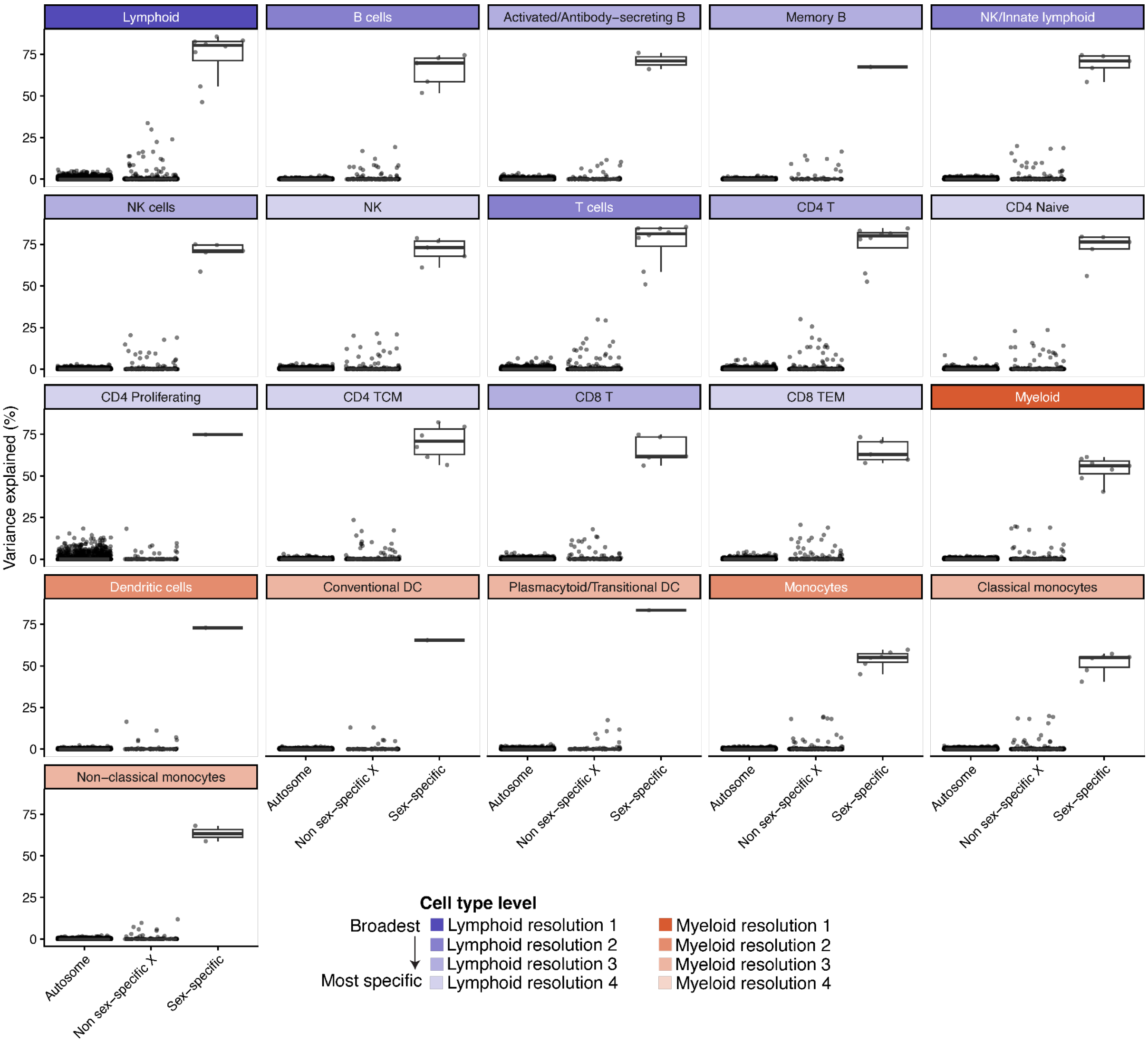



**Supplementary Figure 8 | Variance of sex-specific genes explained by biological sex across cell types and lineages.** Sex-specific genes (XIST and Y-chromosome non-PAR regions) have a high proportion of their variance explained by sex compared to non sex-specific X genes and autosomal genes across all cell type levels and cell types demonstrating the effectiveness of the variance explained analysis at detecting true effects.

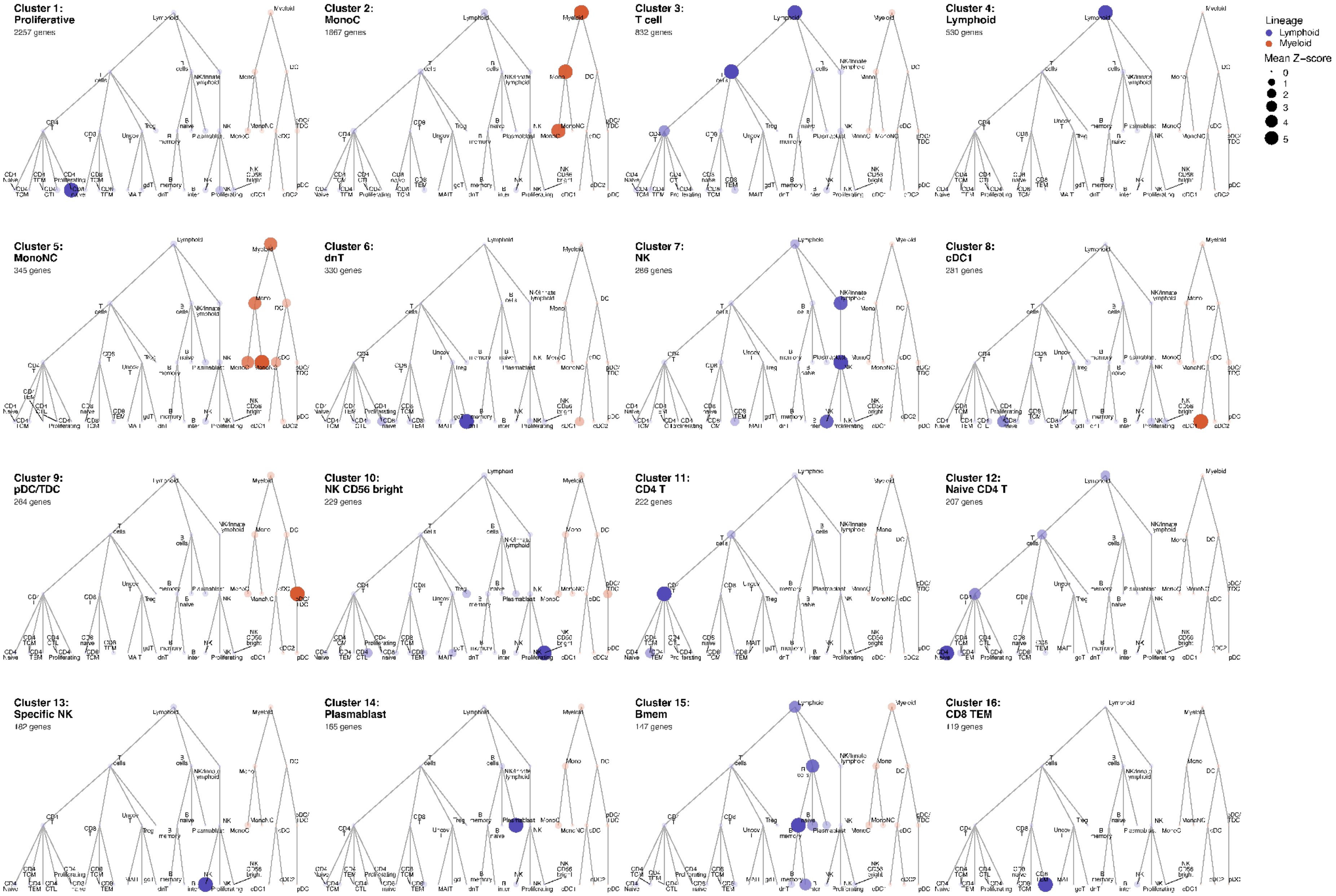

Cluster 1: Proliferative
2257 genes
Lymphoid Myeloid
T cells B cells NK/Innate lymphoid Mono DC
CD4 T CD8 T Uncov T Treg B memory B naive Plasmablast NK MonoC MonoNC cDC pDC/TDC
CD4 Naive CD4 TCM CD4 TEM CD4 CTL CD4 Proliferating CD8 naive CD8 TCM CD8 TEM MAIT gdT dnT B memory B inter NK NK Proliferating NK CD56 bright cDC1 cDC2 pDC

Cluster 2: MonoC
1867 genes
Lymphoid Myeloid
T cells B cells NK/Innate lymphoid Mono DC
CD4 T CD8 T Uncov T Treg B memory B naive Plasmablast NK MonoC MonoNC cDC pDC/TDC
CD4 Naive CD4 TCM CD4 TEM CD4 CTL CD4 Proliferating CD8 naive CD8 TCM CD8 TEM MAIT gdT dnT B memory B inter NK NK Proliferating NK CD56 bright cDC1 cDC2 pDC

Cluster 3: T cell
832 genes
Lymphoid Myeloid
T cells B cells NK/Innate lymphoid Mono DC
CD4 T CD8 T Uncov T Treg B memory B naive Plasmablast NK MonoC MonoNC cDC pDC/TDC
CD4 Naive CD4 TCM CD4 TEM CD4 CTL CD4 Proliferating CD8 naive CD8 TCM CD8 TEM MAIT gdT dnT B memory B inter NK NK Proliferating NK CD56 bright cDC1 cDC2 pDC

Cluster 4: Lymphoid
530 genes
Lymphoid Myeloid
T cells B cells NK/Innate lymphoid Mono DC
CD4 T CD8 T Uncov T Treg B memory B naive Plasmablast NK MonoC MonoNC cDC pDC/TDC
CD4 Naive CD4 TCM CD4 TEM CD4 CTL CD4 Proliferating CD8 naive CD8 TCM CD8 TEM MAIT gdT dnT B memory B inter NK NK Proliferating NK CD56 bright cDC1 cDC2 pDC

Lineage
Lymphoid
Myeloid
Mean Z−score
0
1
2
3
4
5

Cluster 5: MonoNC
345 genes
Lymphoid Myeloid
T cells B cells NK/Innate lymphoid Mono DC
CD4 T CD8 T Uncov T Treg B memory B naive Plasmablast NK MonoC MonoNC cDC pDC/TDC
CD4 Naive CD4 TCM CD4 TEM CD4 CTL CD4 Proliferating CD8 naive CD8 TCM CD8 TEM MAIT gdT dnT B memory B inter NK NK Proliferating NK CD56 bright cDC1 cDC2 pDC

Cluster 6: dnT
330 genes
Lymphoid Myeloid
T cells B cells NK/Innate lymphoid Mono DC
CD4 T CD8 T Uncov T Treg B memory B naive Plasmablast NK MonoC MonoNC cDC pDC/TDC
CD4 Naive CD4 TCM CD4 TEM CD4 CTL CD4 Proliferating CD8 naive CD8 TCM CD8 TEM MAIT gdT dnT B memory B inter NK NK Proliferating NK CD56 bright cDC1 cDC2 pDC

Cluster 7: NK
286 genes
Lymphoid Myeloid
T cells B cells NK/Innate lymphoid Mono DC
CD4 T CD8 T Uncov T Treg B memory B naive Plasmablast NK MonoC MonoNC cDC pDC/TDC
CD4 Naive CD4 TCM CD4 TEM CD4 CTL CD4 Proliferating CD8 naive CD8 TCM CD8 TEM MAIT gdT dnT B memory B inter NK NK Proliferating NK CD56 bright cDC1 cDC2 pDC

Cluster 8: cDC1
281 genes
Lymphoid Myeloid
T cells B cells NK/Innate lymphoid Mono DC
CD4 T CD8 T Uncov T Treg B memory B naive Plasmablast NK MonoC MonoNC cDC pDC/TDC
CD4 Naive CD4 TCM CD4 TEM CD4 CTL CD4 Proliferating CD8 naive CD8 TCM CD8 TEM MAIT gdT dnT B memory B inter NK NK Proliferating NK CD56 bright cDC1 cDC2 pDC

Cluster 9: pDC/TDC
264 genes
Lymphoid Myeloid
T cells B cells NK/Innate lymphoid Mono DC
CD4 T CD8 T Uncov T Treg B memory B naive Plasmablast NK MonoC MonoNC cDC pDC/TDC
CD4 Naive CD4 TCM CD4 TEM CD4 CTL CD4 Proliferating CD8 naive CD8 TCM CD8 TEM MAIT gdT dnT B memory B inter NK NK Proliferating NK CD56 bright cDC1 cDC2 pDC

Cluster 10: NK CD56 bright
229 genes
Lymphoid Myeloid
T cells B cells NK/Innate lymphoid Mono DC
CD4 T CD8 T Uncov T Treg B memory B naive Plasmablast NK MonoC MonoNC cDC pDC/TDC
CD4 Naive CD4 TCM CD4 TEM CD4 CTL CD4 Proliferating CD8 naive CD8 TCM CD8 TEM MAIT gdT dnT B memory B inter NK NK Proliferating NK CD56 bright cDC1 cDC2 pDC

Cluster 11: CD4 T
222 genes
Lymphoid Myeloid
T cells B cells NK/Innate lymphoid Mono DC
CD4 T CD8 T Uncov T Treg B memory B naive Plasmablast NK MonoC MonoNC cDC pDC/TDC
CD4 Naive CD4 TCM CD4 TEM CD4 CTL CD4 Proliferating CD8 naive CD8 TCM CD8 TEM MAIT gdT dnT B memory B inter NK NK Proliferating NK CD56 bright cDC1 cDC2 pDC

Cluster 12: Naive CD4 T
207 genes
Lymphoid Myeloid
T cells B cells NK/Innate lymphoid Mono DC
CD4 T CD8 T Uncov T Treg B memory B naive Plasmablast NK MonoC MonoNC cDC pDC/TDC
CD4 Naive CD4 TCM CD4 TEM CD4 CTL CD4 Proliferating CD8 naive CD8 TCM CD8 TEM MAIT gdT dnT B memory B inter NK NK Proliferating NK CD56 bright cDC1 cDC2 pDC

Cluster 13: Specific NK
182 genes
Lymphoid Myeloid
T cells B cells NK/Innate lymphoid Mono DC
CD4 T CD8 T Uncov T Treg B memory B naive Plasmablast NK MonoC MonoNC cDC pDC/TDC
CD4 Naive CD4 TCM CD4 TEM CD4 CTL CD4 Proliferating CD8 naive CD8 TCM CD8 TEM MAIT gdT dnT B memory B inter NK NK Proliferating NK CD56 bright cDC1 cDC2 pDC

Cluster 14: Plasmablast
165 genes
Lymphoid Myeloid
T cells B cells NK/Innate lymphoid Mono DC
CD4 T CD8 T Uncov T Treg B memory B naive Plasmablast NK MonoC MonoNC cDC pDC/TDC
CD4 Naive CD4 TCM CD4 TEM CD4 CTL CD4 Proliferating CD8 naive CD8 TCM CD8 TEM MAIT gdT dnT B memory B inter NK NK Proliferating NK CD56 bright cDC1 cDC2 pDC

Cluster 15: Bmem
147 genes
Lymphoid Myeloid
T cells B cells NK/Innate lymphoid Mono DC
CD4 T CD8 T Uncov T Treg B memory B naive Plasmablast NK MonoC MonoNC cDC pDC/TDC
CD4 Naive CD4 TCM CD4 TEM CD4 CTL CD4 Proliferating CD8 naive CD8 TCM CD8 TEM MAIT gdT dnT B memory B inter NK NK Proliferating NK CD56 bright cDC1 cDC2 pDC

Cluster 16: CD8 TEM
119 genes
Lymphoid Myeloid
T cells B cells NK/Innate lymphoid Mono DC
CD4 T CD8 T Uncov T Treg B memory B naive Plasmablast NK MonoC MonoNC cDC pDC/TDC
CD4 Naive CD4 TCM CD4 TEM CD4 CTL CD4 Proliferating CD8 naive CD8 TCM CD8 TEM MAIT gdT dnT B memory B inter NK NK Proliferating NK CD56 bright cDC1 cDC2 pDC

**Supplementary Figure 9 | Patterns of ancestry impacts on gene expression variation across cell populations.** Hierarchical clustering identified 16 groups of genes that were impacted by genetic ancestries in specific cell types. This shows the Z-score standardised effects for all genes in each cluster across all celltypes.

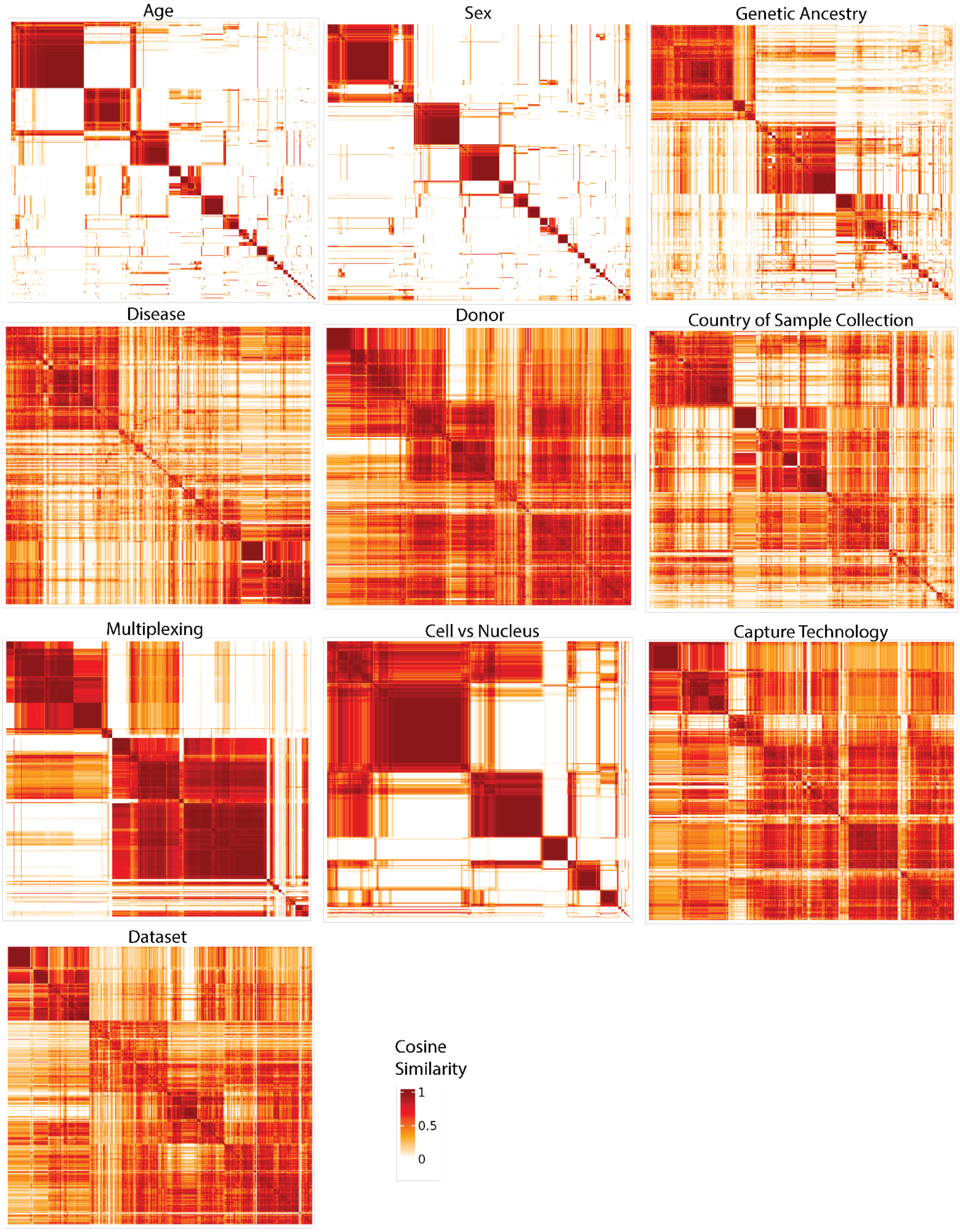


**Supplementary Figure 10 | Cosine similarity of genes for each variable across all cell types and cell levels.** The cosine similarity of each gene across all cell types and cell type levels for the covariates tested demonstrates strongest clustering for Age, Sex and Genetic Ancestry indicating there are specific clusters of genes consistently impacted by Sex, Age and Genetic Ancestry across cell types and cell type lineages. Multiplexing and Cell vs Nucleus also demonstrate large groups of genes similarly impacted. The other variables have less clear delineations between clusters of genes indicating the impact of those variables is more consistent across the entire genome.

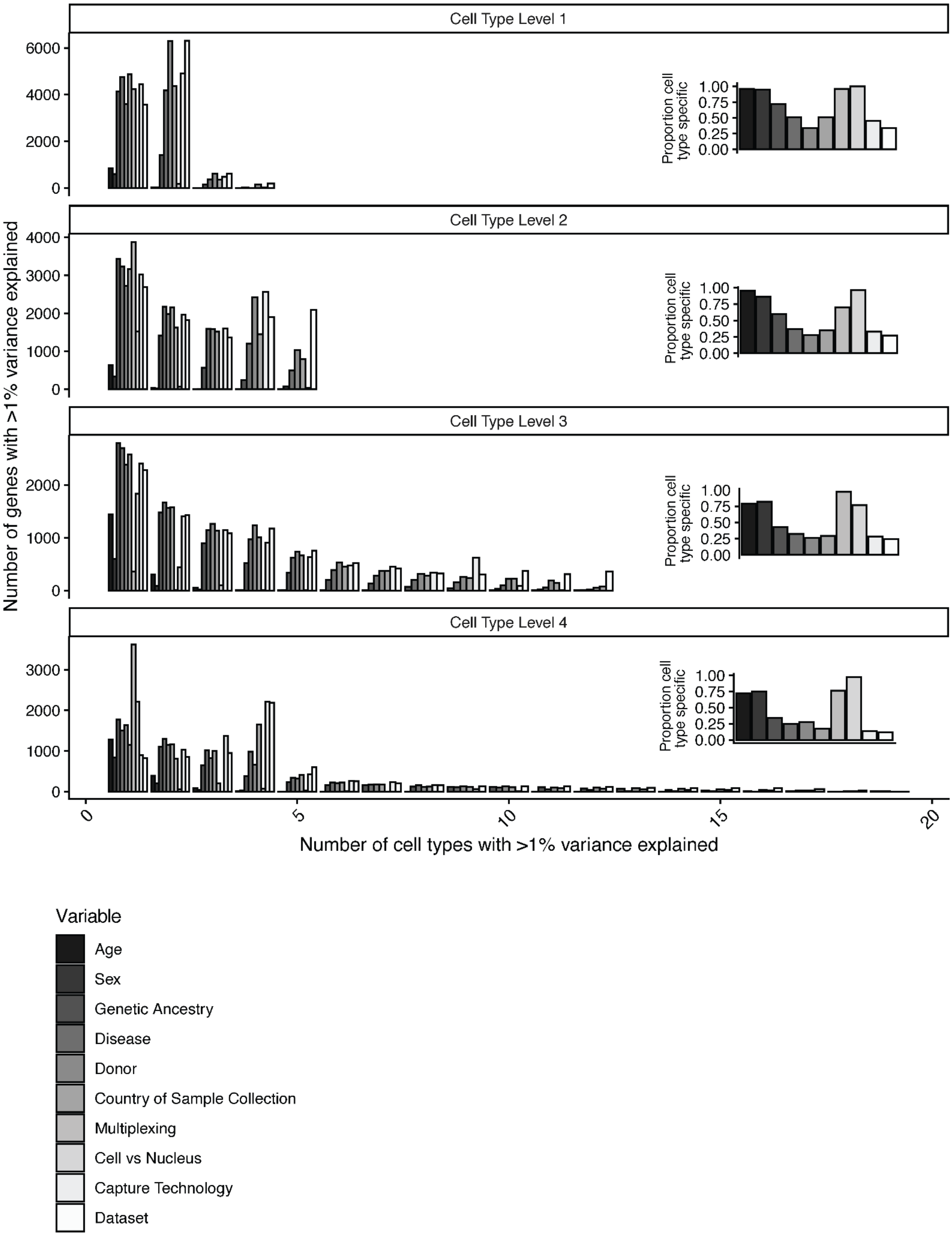


**Supplementary Figure 11 | Cell type specificity of variable impact on gene expression.** Of the biological variables, Sex, Age and Genetic Ancestry demonstrate the largest proportion of cell type-specific impacts across the cell type levels. Multiplexing and Cell vs Nucleus demonstrate high cell type specificity of the technical variables tested.

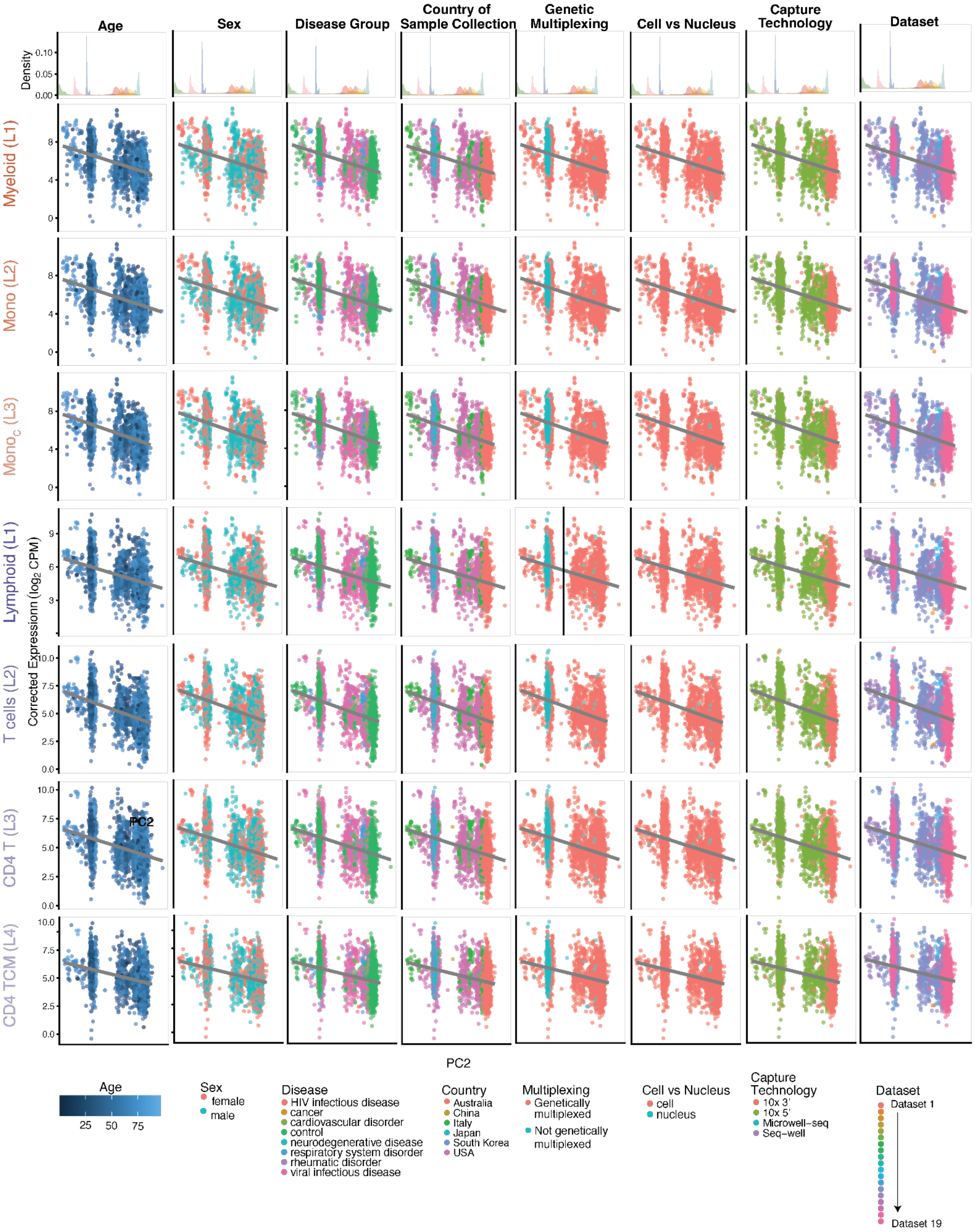


**Supplementary Figure 12 | Other variables are not confounded with the genetic ancestry association with IFI44L expression.** Comparing other variables measured in these single-cell samples indicates no confounding suggesting the identified effects are due to genetic ancestry.

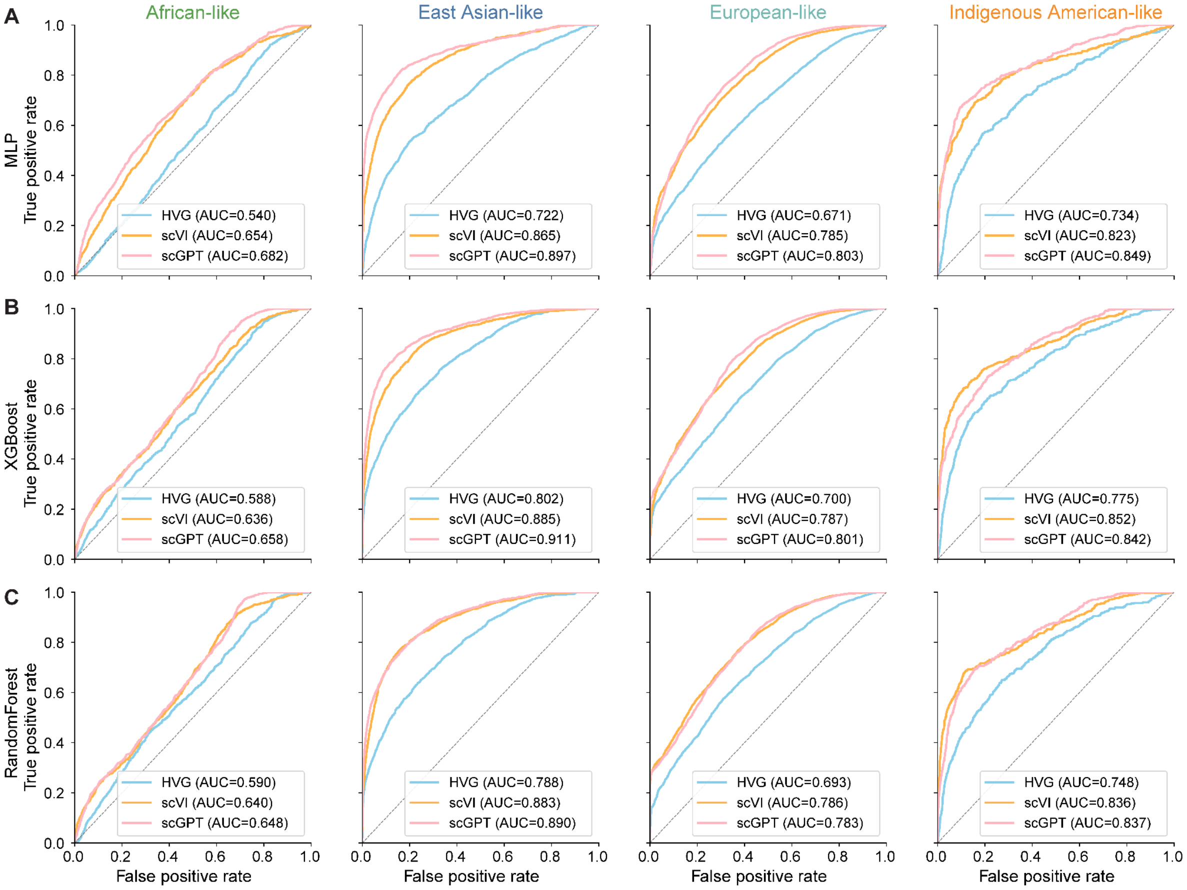


**Supplementary Figure 13 | Majority class prediction performance of foundation models** (**A-C**) Per-ancestry one-versus-rest ROC curves for three embedding approaches (HVG baseline, scVI, and scGPT), with AUC across MLP (**A**), XGBoost (**B**) and Random Forest (**C**) are shown for each ancestry group (African-like, East Asian-like, European-like, and Indigenous American-like). AUC: Area Under the Curve; HVG: highly variable genes; MLP: Multilayer Perceptron; XGBoost: eXtreme Gradient Boosting; PC: principal component; ROC: Receiver Operating Characteristic; scVI: single-cell Variational Inference; scGPT: single-cell foundation model.

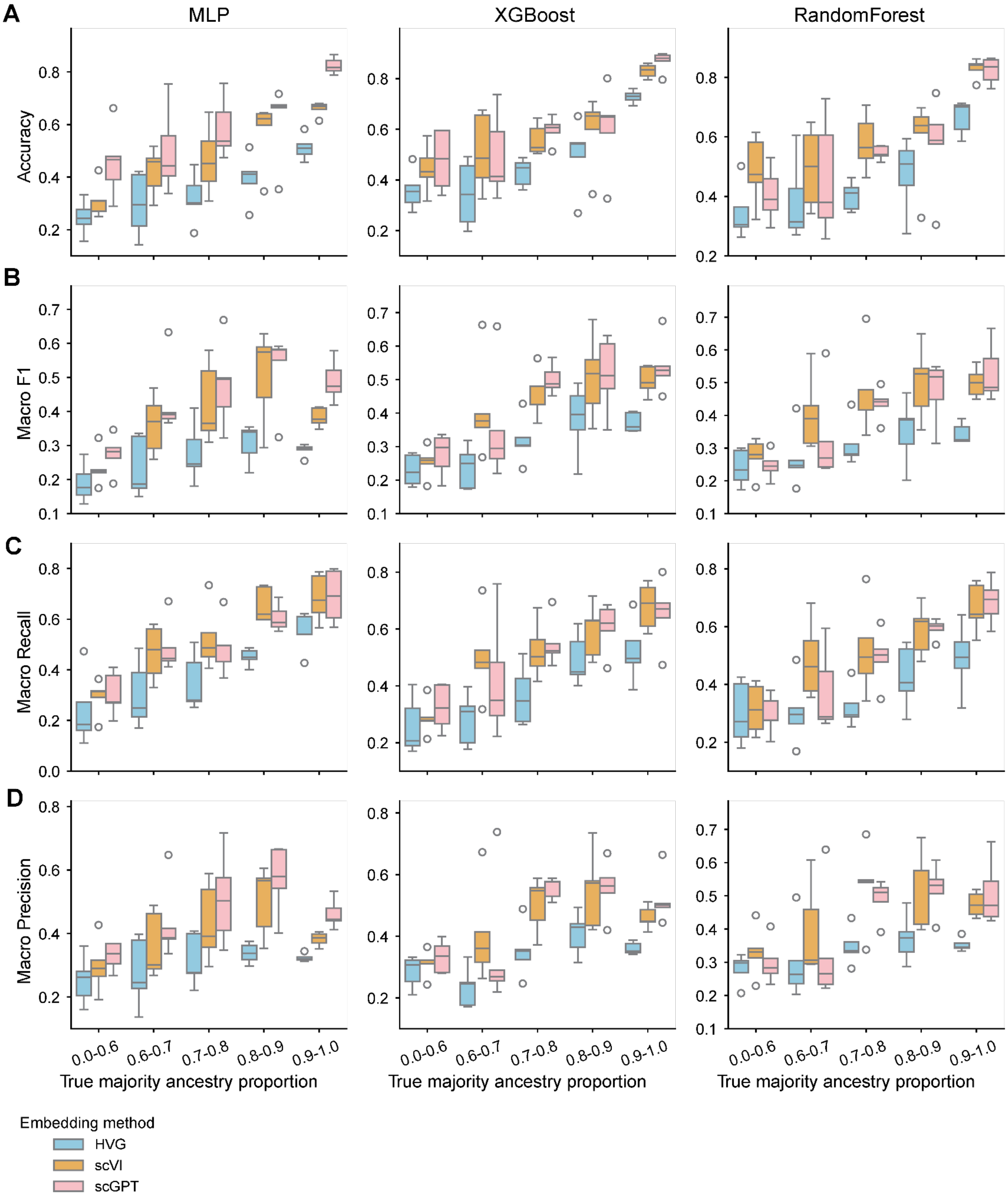



**Supplementary Figure 14 | Performance of ancestry prediction by foundation models.** (**A-D**) The accuracy (**A**), Macro F1 (**B**), Macro Recall (**C**) and Macro Precision (**D**) for the three linear probes MLP (left), XGBoost (middle) and Random Forest (left) across ranges of ancestry proportions. MLP: Multilayer Perceptron; XGB: eXtreme Gradient Boosting.

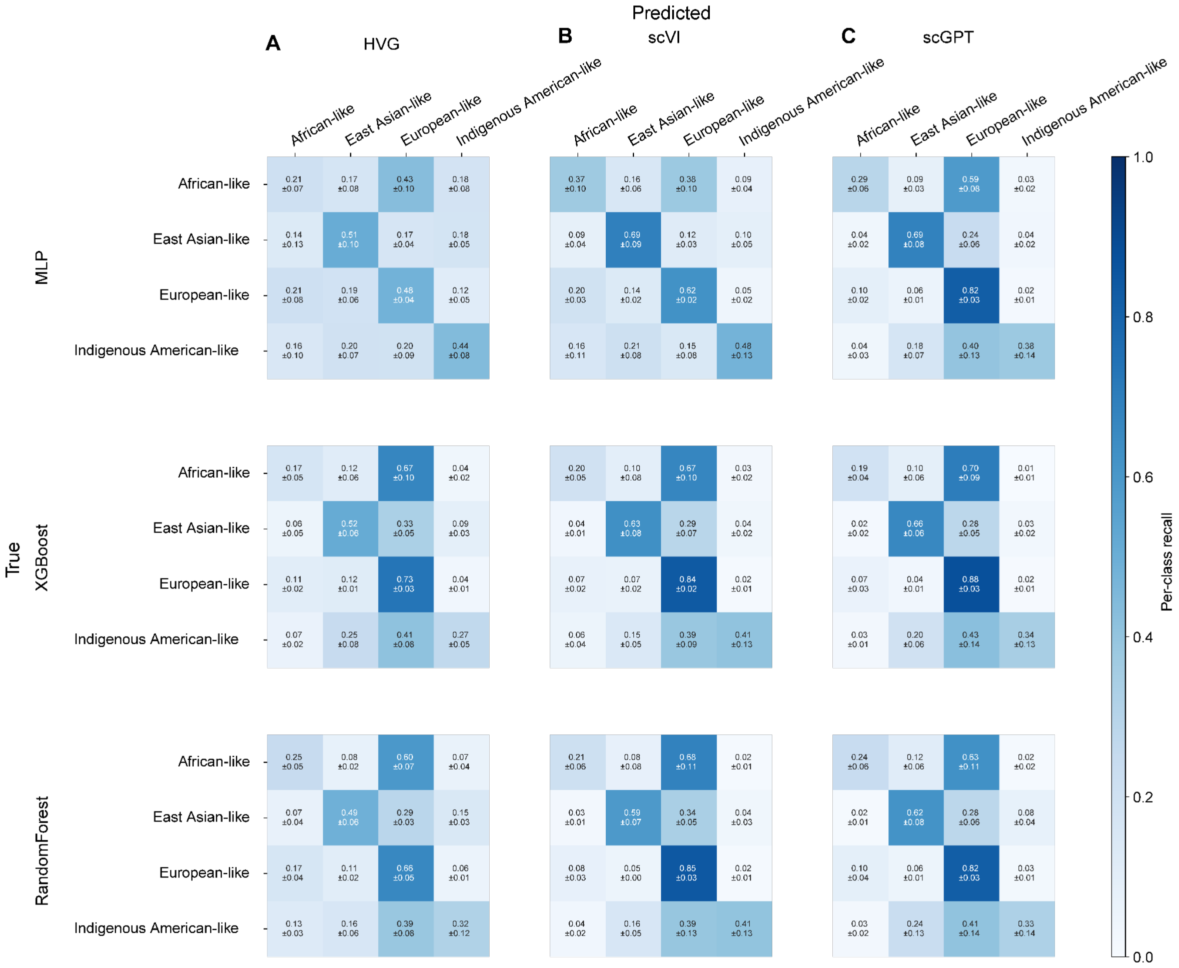


**Supplementary Figure 15 | Confusion matrices of foundation model performance predicting the largest ancestry contribution.** Performance of (**A**) HVG, (**B**) scVI and (**C**) scGPT at predicting the largest ancestral group across different ancestries across MLP, XGBoost and RandomForest linear probes. HVG: highly variable genes; MLP: Multilayer Perceptron; XGBoost: eXtreme Gradient Boosting; scVI: single-cell Variational Inference; scGPT: single-cell foundation model.

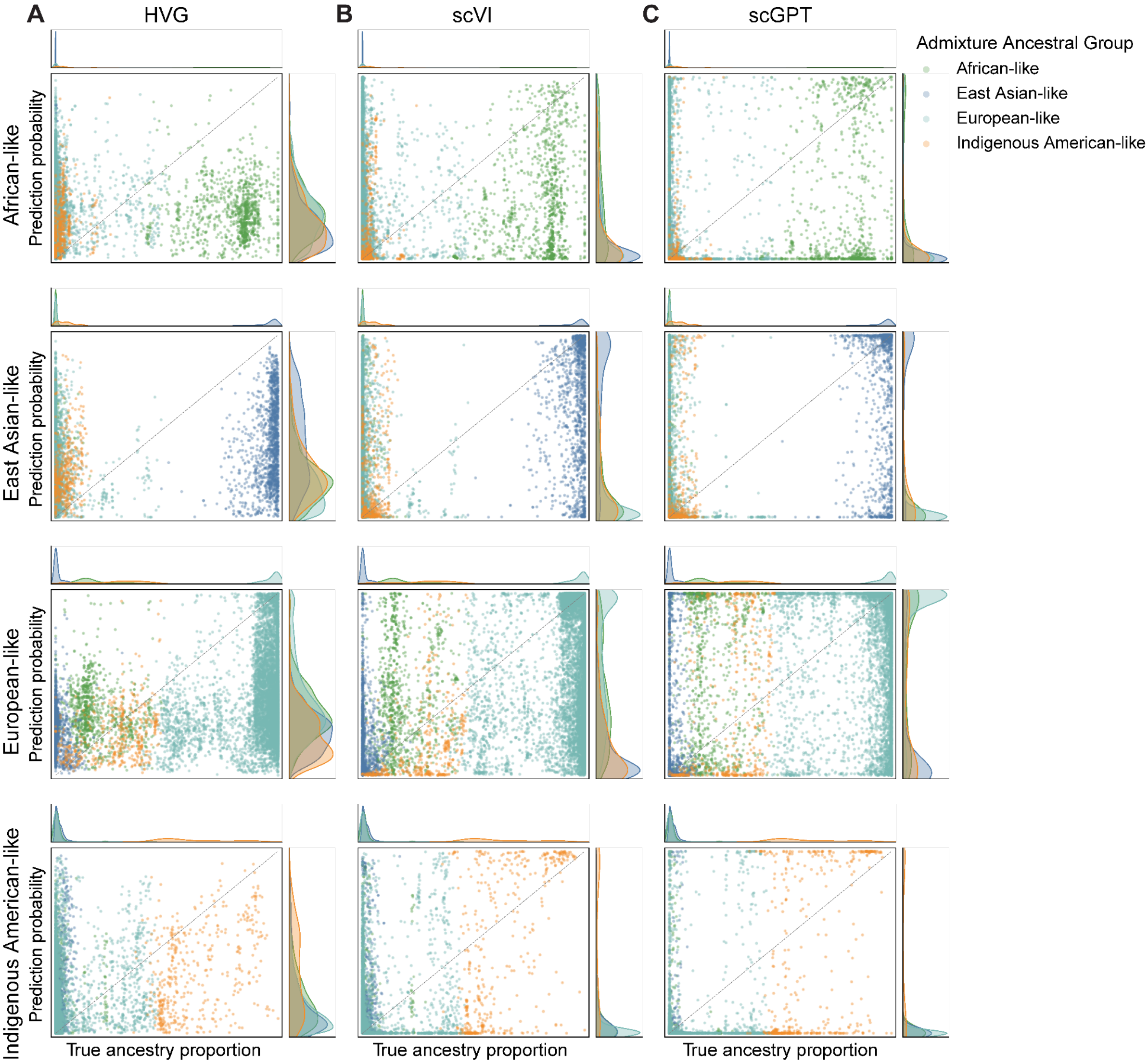



**Supplementary Figure 16 | Accuracy of foundation model prediction of sample admixture.** Scatter plots of genetic ancestry estimated (x-axis) versus foundation model-predicted (y-axis) ancestry proportions for each reference ancestry group using HVG (**A**), scVI (**B**) and scGPT (**C**) embeddings with an MLP linear probe, with marginal density distributions shown. A diagonal dashed line indicates a perfect prediction. HVG: highly variable genes; scVI: single-cell Variational Inference; scGPT: single-cell foundation model.

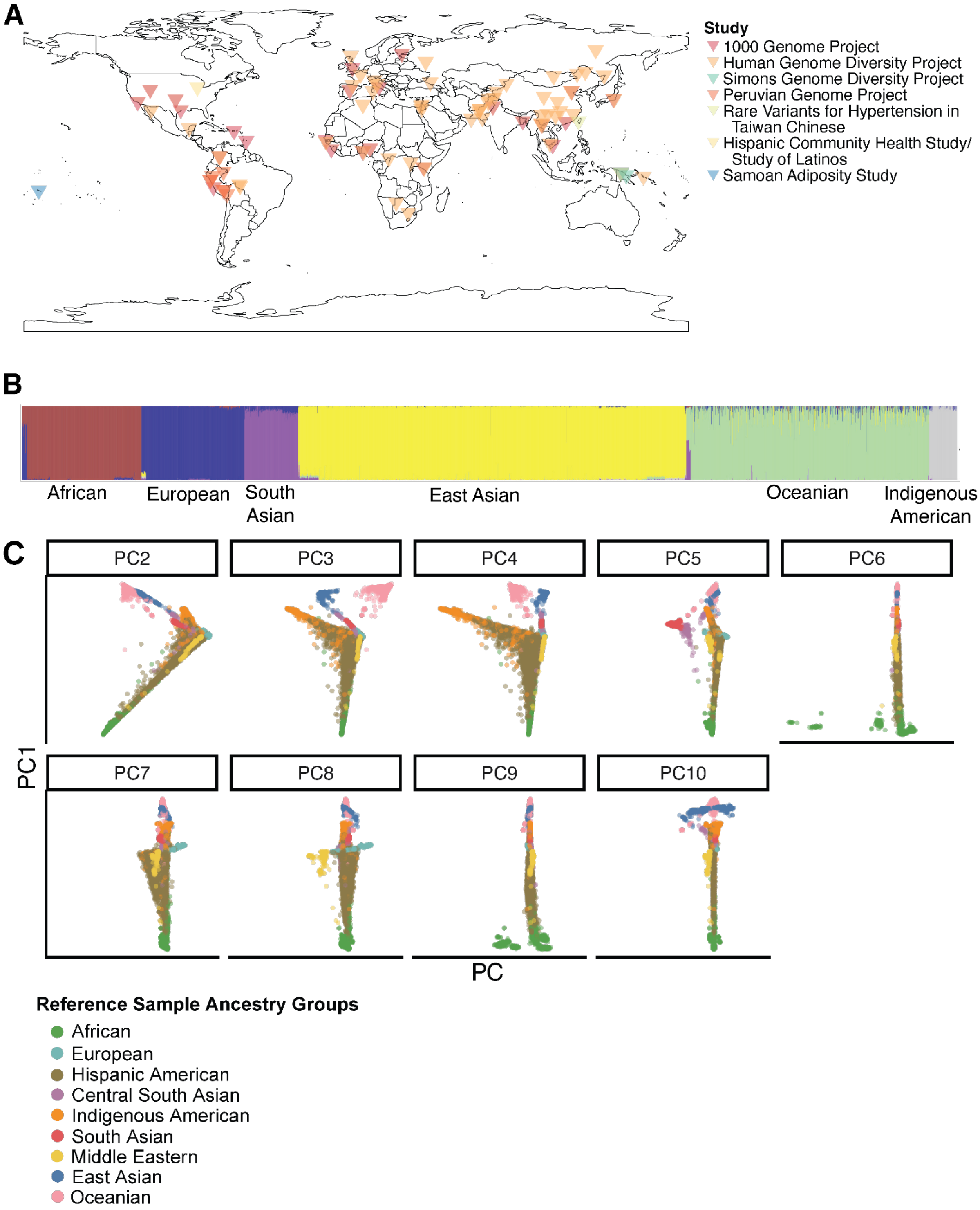


**Supplementary Figure 17 | A diverse whole-genome reference for single-cell ancestry inference.** (**A**) We assembled a reference using whole-genome sequencing data from 9,824 individuals including three publicly available datasets (1000 Genomes Project, Human Genome Diversity Project and) Peruvian Genome Project and four controlled access whole-genome sequencing datasets (Peruvian Genome Diversity Project, Rare Variants for Hypertension in Taiwan Chinese, Hispanic Community Health Study/Study of Latinos and the Samoan Adiposity Study). (**B**) Samples at cluster at K=6 that were included to generate an allele frequency reference used to predict ancestry proportions in single-cell samples. (**C**) All samples from the reference were used to generate a diverse principal component space across 10 principal components. PC: principal component.
